# XSoma3D a large scale neuronal dataset revealing cross species generalization in label free microscopy

**DOI:** 10.64898/2026.12.14.773853

**Authors:** Viktor Pál, Miroslav Maiurov, Zoltán Péterfi, Mariachiara Stellato, Pál Barzó, Gábor Molnár, Gábor Tamás, Filippo Piccinini, Péter Horváth

**Affiliations:** Synthetic and System Biology Unit, HUN-REN Biological Research Centre, Temesvári krt. 62, 6726 Szeged, Hungary; Doctoral School of Biology, University of Szeged, Közép fasor 52., 6726 Szeged, Hungary; HUN-REN Office for Supported Research Groups, HUN-REN BIOMAG Research Group, Piarista u. 4, 1052, Budapest, Hungary; Doctoral School of Experimental and Preventive Medicine, University of Szeged, Dugonics square 13, 6720 Szeged, Hungary; HUN-REN-SZTE Research Group for Cortical Microcircuits, Department of Physiology, Anatomy and Neuroscience, University of Szeged, Közép fasor 52., 6726 Szeged, Hungary; Department of Physics and Astronomy “Augusto Righi” (DIFA), University of Bologna, Via Zamboni 33, 40126 Bologna, Italy; National Institute of Nuclear Physics (INFN), Viale Carlo Berti Pichat 6, 40127 Bologna, Italy; Department of Neurosurgery, Albert Szent-Györgyi Medical School, University of Szeged, Semmelweis u. 6, 6725 Szeged, Hungary; Department of Medical and Surgical Sciences (DIMEC), University of Bologna, Via Irnerio 49, 40126 Bologna, Italy; IRCCS Istituto Romagnolo per lo Studio dei Tumori (IRST) “Dino Amadori”, Via Piero Maroncelli 40, 47014 Meldola (FC), Italy; Single-Cell Technologies Ltd, Szeged, Jobb fasor 6-10., 6726 Szeged, Hungary; Institute of AI for Health, Helmholtz Zentrum München, Ingolstädter Landstraße 1, 85764 Neuherberg, Germany

**Keywords:** 3D neuronal soma segmentation, Label-free microscopy, Oblique illumination, Dodt gradient contrast, Cross-modality transfer, Domain generalization, Human brain tissue

## Abstract

Segmenting neurons in three dimensional label free microscopy using oblique illumination or Dodt gradient contrast remains challenging owing to shadowing, anisotropic contrast and low signal to noise ratios. How segmentation models generalize across imaging modalities and species remains unclear, limiting automated patch clamp systems reliant on accurate soma localization.

Here we introduce XSoma3D, an openly available annotated dataset comprising 240 volumetric stacks and 6,479 neuronal somata from mouse, rat and human brain tissue. Benchmarking reveals performance differences across architectures and imaging modalities, with nnU-Net v2 and Cellpose-SAM achieving the highest Aggregated Jaccard Index. For nnU-Net v2, combining data from multiple species improves segmentation in human tissue, while models trained exclusively on rodents reach 84–86% of the accuracy of models trained on human data. Generalization across imaging modalities is asymmetric, favoring transfer from Dodt gradient contrast to oblique images. These findings identify imaging modality as a major barrier to generalization and establish XSoma3D as a reference resource for robust neuronal segmentation.

## Introduction

Three-dimensional (3D) imaging techniques have become an invaluable part of modern neuroscience, aiding in the detailed study of cellular morphology, the spatial organization of cellular constituents, and the architecture of microcircuits. In functional and physiological studies, label-free techniques have become particularly useful^1^. In neurobiology, oblique illumination, DGC, and differential interference contrast (DIC) are the primary label-free modalities. Among them, DIC microscopy has been one of the earliest techniques to provide high-resolution images^2^ of neuronal structures for which there is a strong optical gradient due to edges and interfaces^3^. While DIC provides high-resolution gradient contrast primarily in thin specimens, oblique illumination^4^ and DGC^5^ microscopy offer superior cell visualization in thick, scattering tissue^6^. The present study focuses on the latter two visualization techniques as modalities.

While these techniques are now commonplace in live brain slice imaging and patch-clamp recordings, the following data analysis pipeline, particularly the automated 3D segmentation step, is still a major challenge. In an ideal analytical framework, segmentation algorithms would operate robustly across imaging modalities, producing consistent and biologically accurate reconstructions regardless of differences in contrast mechanisms^7^. Such modality-invariant approaches would enable standardized quantitative analysis, improve reproducibility across laboratories, and facilitate large-scale studies of neuronal populations. In practice, however, segmentation methods are highly sensitive to imaging modality^8^.

Reliable 3D neuronal soma segmentation is also highly relevant for emerging automated electrophysiology platforms, where robotic patch-clamp systems depend on accurate localization of neuronal somata and surrounding tissue structures to guide pipette targeting and trajectory planning^9^. For automated measurements of neuronal circuits, knowledge of the precise 3D positions of cells is particularly important, as it enables the selection of nearby neurons, estimation of intercellular distances, and more efficient targeting of putative synaptically connected pairs. In this context, robust segmentation across imaging modalities could substantially improve the precision, speed, and scalability of automated patch-clamp recordings in both animal and human tissue^10^.

Differences in illumination geometry, optical transfer functions, and gradient encoding result in substantial variations in image appearance between oblique illumination and DGC. Consequently, these two modalities provide a natural setting for testing whether segmentation models learn transferable anatomical representations or modality-specific appearance cues. Models trained on one modality may fail to generalize to the other, leading to inconsistent segmentation quality and limiting their applicability in heterogeneous experimental settings^11^. A wide range of approaches has been proposed to address cell and neuron segmentation. Classical image processing techniques, including thresholding, watershed segmentation, and edge-based methods^12^, have shown limited success in label-free microscopy due to low contrast and complex background structures. More recently, deep learning-based methods such as U-Net^13^, StarDist^14^, and Cellpose^15^ have significantly advanced the state of the art in biomedical image segmentation^16^, particularly for fluorescence microscopy^17,18^.

Extensions to 3D data, including 3D U-Net architectures^19^, have further improved volumetric segmentation performance. However, these methods are typically developed and validated on fluorescence or high-contrast brightfield datasets and often perform poorly on visually DIC-like modalities, where intensity patterns reflect optical gradients rather than direct structural boundaries^20^. Furthermore, most existing studies focus on single-modality datasets, and systematic cross-modality evaluations remain scarce^21^. The lack of robust segmentation in label-free 3D microscopy has both direct and indirect consequences. The inability to integrate data across imaging modalities limits reproducibility and hinders comparative studies across laboratories and experimental protocols. As imaging techniques continue to diversify, the absence of modality-aware computational tools becomes an increasingly critical limitation.

Despite growing interest in domain adaptation and generalization in biomedical imaging^22^, their application to label-free neuronal imaging remains underexplored. Existing datasets are often limited in size, lack high-quality 3D annotations, or are restricted to a single imaging modality, preventing rigorous evaluation of segmentation transfer across modalities and species. In addition, currently available datasets rarely capture variability across biological species, and annotated human neuronal data in label-free 3D microscopy remain limited due to both experimental and ethical constraints^23,24^. Consequently, there is a clear gap in the availability of large-scale, annotated datasets and systematic studies that evaluate segmentation performance across fundamentally different contrast mechanisms such as oblique illumination and DGC, as well as across different biological species.

To address this gap, the present study introduces a large, annotated 3D dataset of neuronal images acquired using both oblique and DGC microscopy, comprising samples from mouse, rat, and human tissue (see Figure 1).

**Figure 1.**
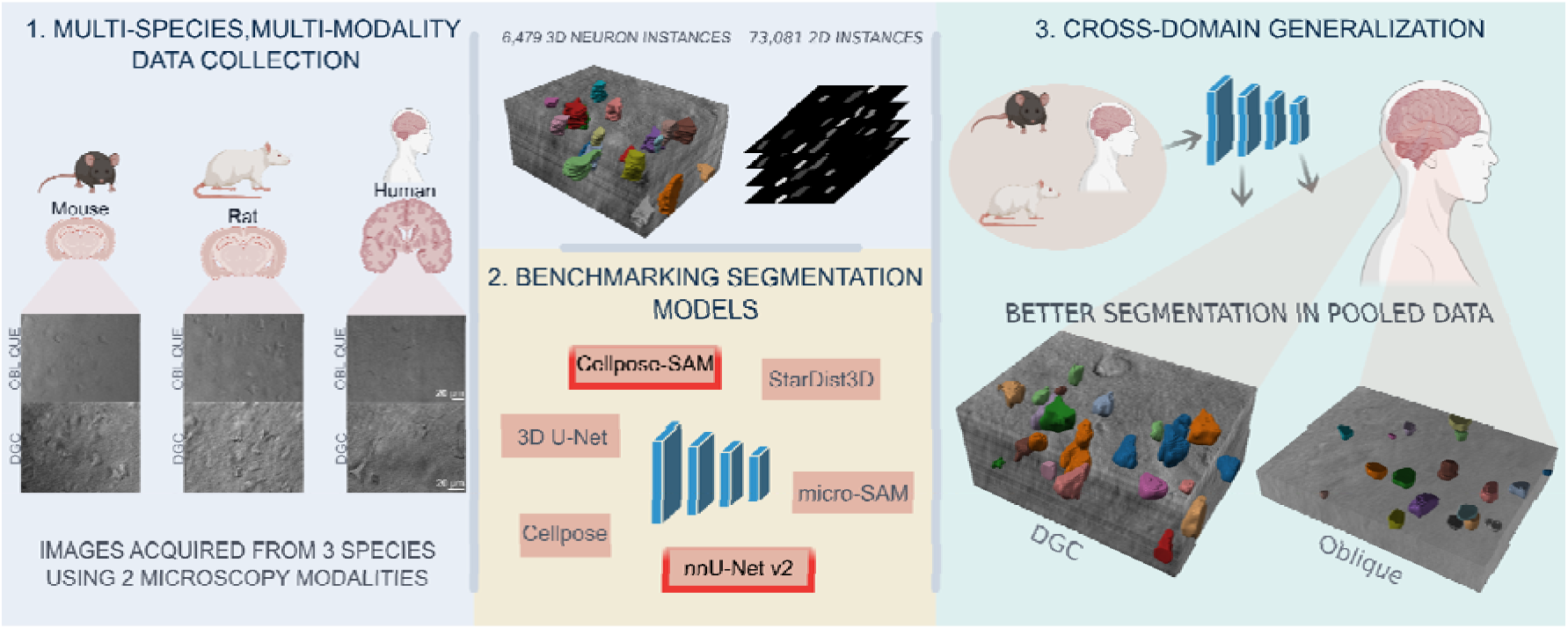
Multi-species 3D label-free neuronal soma dataset and study design. Three-dimensional neuronal image stacks were collected from mouse, rat, and human brain tissue using oblique illumination and Dodt gradient contrast (DGC) microscopy, resulting in 6,479 annotated neuronal soma instances across 240 volumetric stacks. The dataset was used to evaluate six segmentation frameworks: 3D U-Net, nnU-Net v2, Cellpose, Cellpose-SAM, StarDist3D and micro-SAM. The study design includes within-domain model evaluation, cross-species transfer between rodent and human tissue, cross-modality transfer between DGC and oblique illumination, and mixed-species/mixed-modality training. Created in BioRender. Pál, V. (2026) https://BioRender.com/5x76oln, https://BioRender.com/x29xn3q.

Notably, the inclusion of human neuronal data particularly in a label-free, volumetric context represents a rare and valuable resource largely absent from existing datasets in this field. Building on established, widely available deep learning frameworks, we first compare representative segmentation approaches across all species–modality combinations to identify the most reliable model for subsequent cross-domain analysis. We then use this model to investigate cross-modality transfer between oblique illumination and DGC, and cross-species generalization between rodent and human tissue.

Conceptually, we examine cross-modality and cross-species segmentation from a domain generalization perspective^25^, evaluating not only within-domain performance, but also the transferability of learned representations across imaging conditions and biological contexts, including training on mixed-modality data (see Figure 2). By systematically analyzing the interaction between imaging modality and segmentation performance, as well as species-dependent variability, this work aims to provide both an open 3D label-free neuronal imaging resource and a deeper understanding of modality-driven transfer in neuronal soma segmentation. To our knowledge, no prior study has jointly investigated 3D neuron segmentation across both label-free imaging modalities and multiple species. Existing benchmarks either address label-free segmentation in 2D for non-neuronal cell types^20^, benchmark 3D segmentation exclusively on fluorescence data from a single species^26,27^, or focus on a single modality without cross-domain evaluation.

**Figure 2.**
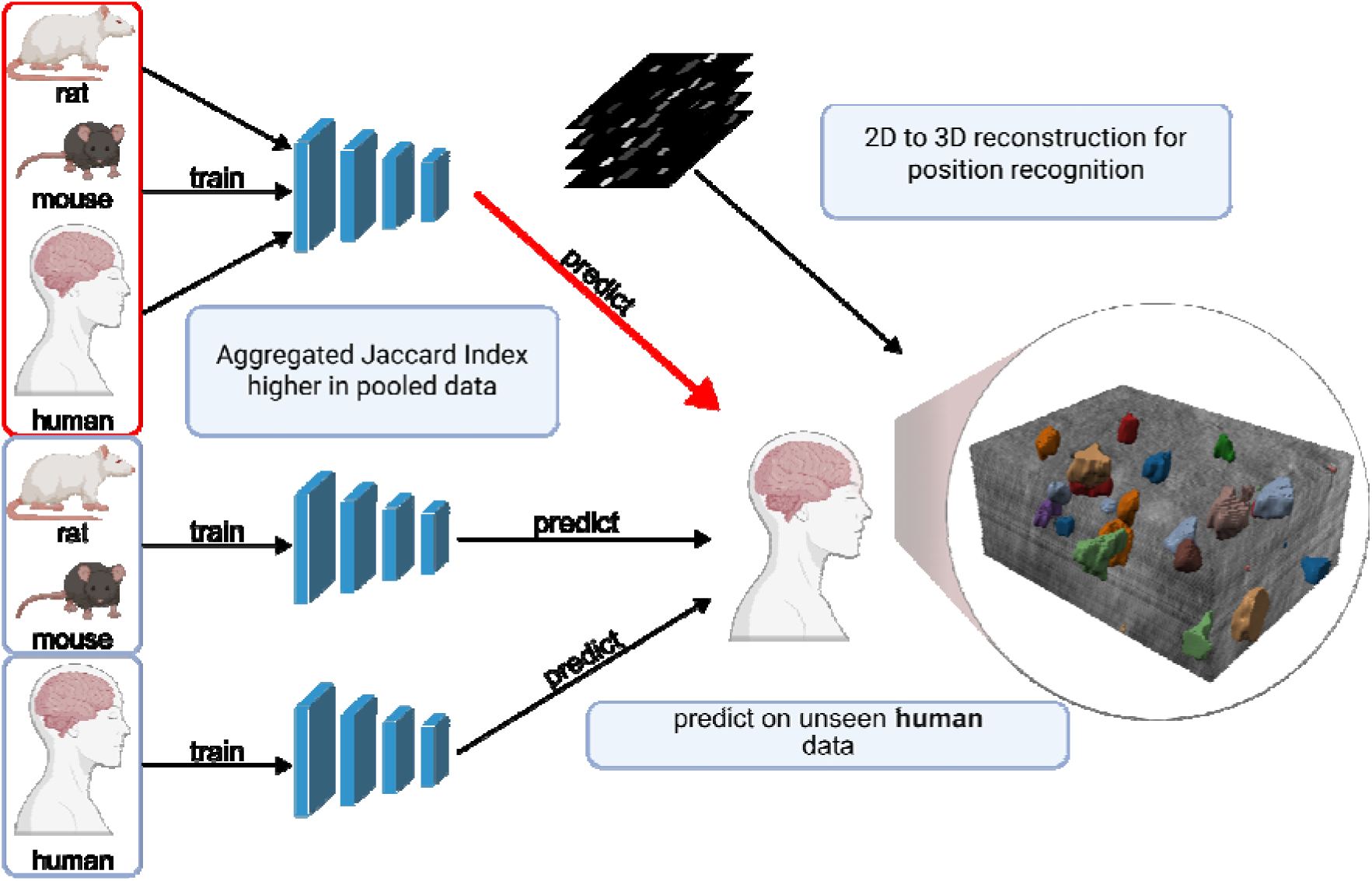
Cross-domain evaluation framework for label-free 3D neuronal soma segmentation. Datasets acquired from mouse, rat, and human brain tissue using DGC and oblique illumination were organized into species-specific, modality-specific, pooled-species, pooled-modality, and mixed-domain training conditions. The framework was used to compare within-domain segmentation, rodent-to-human transfer, DGC-to-oblique and oblique-to-DGC transfer, and training on combined species–modality datasets. Created in BioRender. Pál, V. (2026) https://BioRender.com/5x76oln.

In addition to segmentation analysis, we provide a quantitative morphological analysis of the annotated neuron populations across modalities and species, examining how contrast mechanism and imaging depth influence the observable geometry of neuronal cell bodies. This work advances the field toward label-free 3D neuronal analysis by providing an open human-including resource and by establishing modality-driven transfer as a central challenge for automated neuronal soma segmentation across diverse brain tissues and imaging conditions.

We find that nnU-Net v2 and the foundation-model-based Cellpose-SAM segment the somata most accurately, that segmentation accuracy is strongly modality-dependent, and that for both methods models trained on DGC data transfer to oblique data better than the reverse. For nnU-Net v2, rodent-trained models segment human tissue with 84–86% of the AJI of models trained on human data of the same modality, and pooling species within a modality maintains or improves accuracy, whereas Cellpose-SAM, trained in the same experiments, generalizes less well. Together, these findings demonstrate that cross-species neuronal segmentation is feasible even without human training annotations, while differences between imaging modalities remain a substantial challenge for model transferability. By making XSoma3D, trained models and code openly available, we provide a reference resource for systematic evaluation and development of more robust segmentation methods, supporting future applications in automated electrophysiology and neuronal circuit analysis.

## Results

### Overview of benchmark findings

Analysis of the dataset revealed four consistent patterns across species and modalities. First, segmentation performance was strongly modality-dependent, with DGC generally supporting higher accuracy than oblique illumination. Second, cross-modality transfer was asymmetric: DGC-trained models generalized to oblique data better than oblique-trained models generalized to DGC data. Third, within-modality cross-species pooling was the most consistently beneficial training strategy for nnU-Net v2, particularly for scarce human data. Fourth, segmentation errors concentrated systematically at axial object boundaries across models with non-trivial segmentation performance. These findings are detailed below.

### Dataset characteristics and annotation morphology

The final dataset comprises 240 volumetric image stacks with 6,479 3D neuron instances and 73,081 two-dimensional cross-sectional annotations, acquired across three species (rat, mouse, human) and two imaging modalities (oblique illumination and DGC). Each species–modality combination contains 40 volumetric stacks. Table 1 summarizes the dataset composition and key morphological statistics.

**Table 1.** Dataset summary. Each species–modality combination contains 40 volumetric stacks. Pixel size: oblique = 0.171 µm/px (40×, 0.8 NA); DGC = 0.115 µm/px (40×, 0.8 NA). Stack shape = (Z, Y, X) in voxels; Z = number of slices (1 µm z-step). Neurons/slice = apparent annotated neuron yield per slice. Z-extent (norm.) = fraction of stack depth occupied per neuron. Mean 2D area converted to µm² using calibrated pixel sizes. All annotations verified by three independent annotators and a domain specialist.

| **Species** | **Modality** | **Pixel size (µm)** | **Stacks** | **3D Inst.** | **2D Annot.** | **Stack shape (Z × Y × X)** | **Neurons / slice** | **Z-extent (norm.)** | **Mean 2D area (µm<sup>2</sup>)** |
|---|---|---|---|---|---|---|---|---|---|
| Rat | Oblique | 0.171 | 40 | 988 | 9,503 | 40 × 960 × 1280 | 0.62 ± 0.16 | 0.240 ± 0.102 | 146 ± 65 |
| Rat | DGC | 0.115 | 40 | 1,249 | 14,584 | 64 × 964 × 1292 | 0.49 ± 0.13 | 0.182 ± 0.087 | 142 ± 57 |
| Mouse | Oblique | 0.171 | 40 | 1,046 | 13,279 | 30 × 960 × 1280 | 0.87 ± 0.30 | 0.423 ± 0.176 | 105 ± 43 |
| Mouse | DGC | 0.115 | 40 | 1,981 | 19,102 | 61–64 × 964 × 1292 | 0.79 ± 0.24 | 0.154 ± 0.070 | 121 ± 46 |
| Human | Oblique | 0.171 | 40 | 462 | 5,603 | 30 × 960 × 1280 | 0.38 ± 0.21 | 0.404 ± 0.176 | 133 ± 66 |
| Human | DGC | 0.115 | 40 | 753 | 11,010 | 64 × 964 × 1292 | 0.29 ± 0.09 | 0.228 ± 0.101 | 114 ± 53 |
| **Total** |  |  | 240 | 6,479 | 73,081 |  |  |  |  |

Imaging depth differed systematically between modalities, reflecting the physical penetration limits of each technique. Oblique illumination stacks ranged from 30 to 40 slices (30–40 µm at 1 µm z-step), whereas DGC stacks consistently reached 61–64 slices (61–64 µm), corresponding to approximately 1.6–2.1-fold deeper tissue access.

The apparent annotated neuron yield per slice was higher under oblique illumination across all three species. Mouse oblique yielded 0.87 ± 0.30 neurons/slice, followed by rat oblique (0.62 ± 0.16) and human oblique (0.38 ± 0.21). Under DGC, values were lower: mouse DGC (0.79 ± 0.24), rat DGC (0.49 ± 0.13), and human DGC (0.29 ± 0.09). These differences between visualization methods were statistically significant across all species (Mann–Whitney U test, p < 0.001), with oblique showing a 1.3–1.6-fold higher apparent per-slice neuron yield within its shallower accessible imaging range. This metric reflects annotator-visible neurons per slice and should not be interpreted as a measure of true neuronal density or algorithmic detection performance.

Annotated somata occupied a larger fraction of the shallower oblique stacks (normalized z-extent, z-extent / stack depth: 0.24–0.44 vs. 0.15–0.23 for DGC; 30–40 vs. 61–64 slices per stack), although their absolute z-extents were similar in both modalities (mean 9.7–12.7 slices for oblique illumination and 9.7–14.7 slices for DGC). The difference was consistent across all species (p < 10□¹□; ANCOVA confirmed stack depth as a significant covariate, p < 10□¹□) (see Supplementary Figure 1).

The two modalities differ in lateral pixel size (oblique: 0.171 µm/px; DGC: 0.115 µm/px), reflecting different camera configurations under the same 40× objective. A representative visual comparison of both modalities is shown in Figure 3. When mean 2D cross-sectional area per neuron is expressed in calibrated physical units (µm²), annotation sizes are comparable across modalities within each species (e.g., rat oblique 146 ± 65 µm² vs. rat DGC 142 ± 57 µm²; Table 1), suggesting that both modalities captured broadly similar visible soma size ranges.

**Figure 3.**
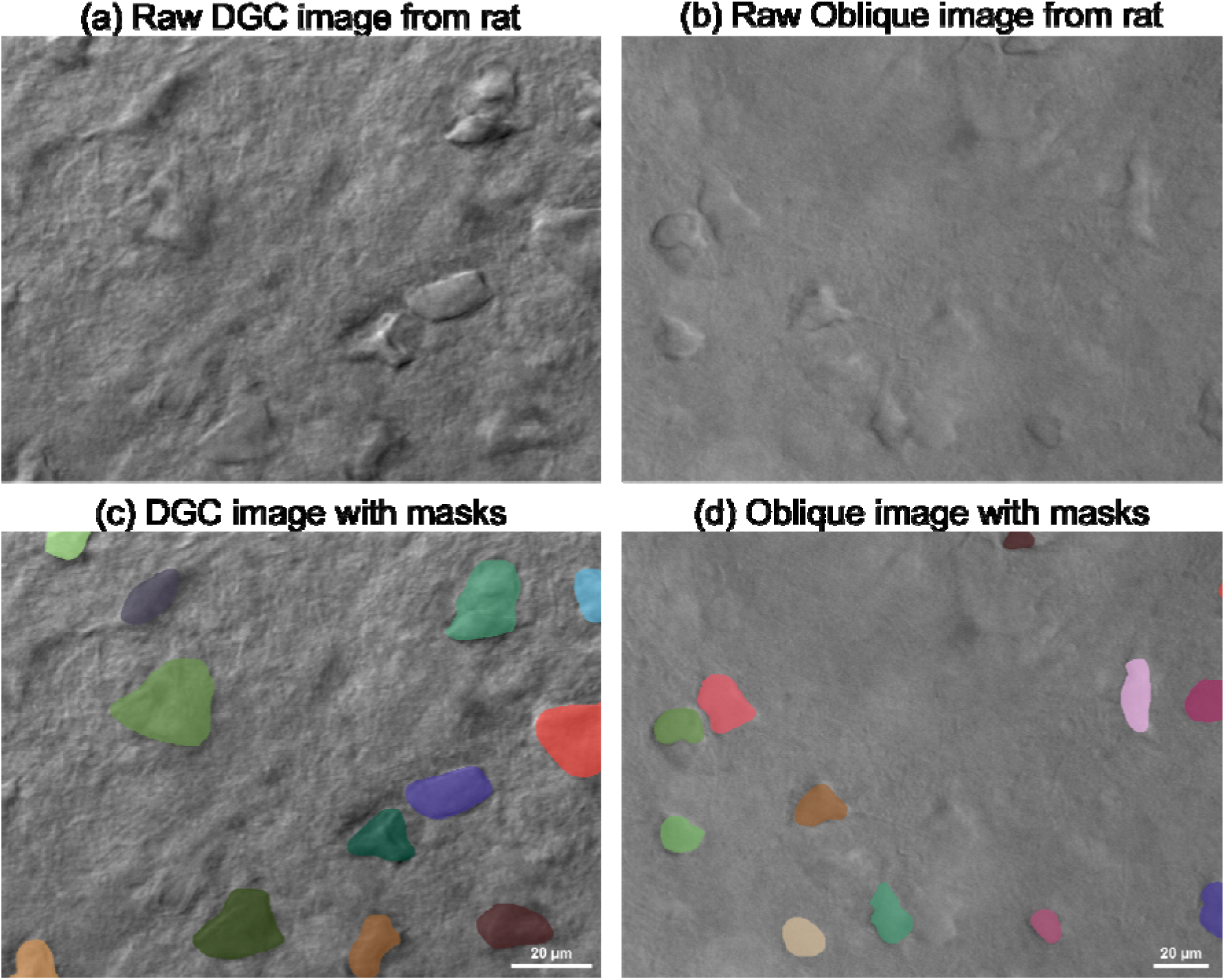
Representative comparison of the two label-free imaging modalities used in this study, illustrated on rat cortical tissue. (a) Raw DGC (Dodt gradient contrast) image showing the characteristic shadow-cast appearance, with neuronal somata exhibiting strong directional gradients and high local contrast against a relatively uniform background. (b) Raw oblique illumination image of comparable rat tissue, demonstrating substantially lower local contrast, more diffuse cell boundaries, and a reduced signal-to-noise ratio relative to DGC. (c) DGC image overlaid with consensus annotation masks (each colour represents the 2D cross-section of a distinct 3D neuron instance), highlighting how the strong gradient signal facilitates instance detection but complicates precise boundary delineation due to shadow asymmetry. (d) Oblique image with consensus annotation masks, illustrating the different contrast appearance and boundary visibility of neuronal somata under oblique illumination. Together, panels (a–d) visualize the modality-specific contrast mechanisms that motivate the cross-domain evaluation: DGC provides high-contrast but artefact-laden cell appearances, whereas oblique illumination yields lower-contrast images with different directional boundary visibility, with both modalities posing distinct challenges for automated 3D neuron segmentation. Scale bars, 20 µm.

All annotations represent observable neuronal cell bodies as visible in the respective imaging modality, rather than complete neuronal morphology. Edge truncation where neurons extend beyond the imaged volume is expected, particularly along the z-axis.

### Within-domain model evaluation

Six segmentation models (nine configurations described in Methods) were evaluated under within-domain conditions, where each model was trained and tested on the same species–modality combination. This evaluation was used to establish reference performance across the dataset and to select a model for subsequent cross-modality and cross-species transfer experiments. Performance was assessed using AJI, object-level F1 at IoU = 0.5, mean Average Precision (mAP@[0.5:0.95]), and pixel-level F1 score. Full results are reported in Supplementary Table S3 and Figure 4. Predictions of all methods on a representative slice of each test set are shown in Supplementary Figure S2.

**Figure 4.**
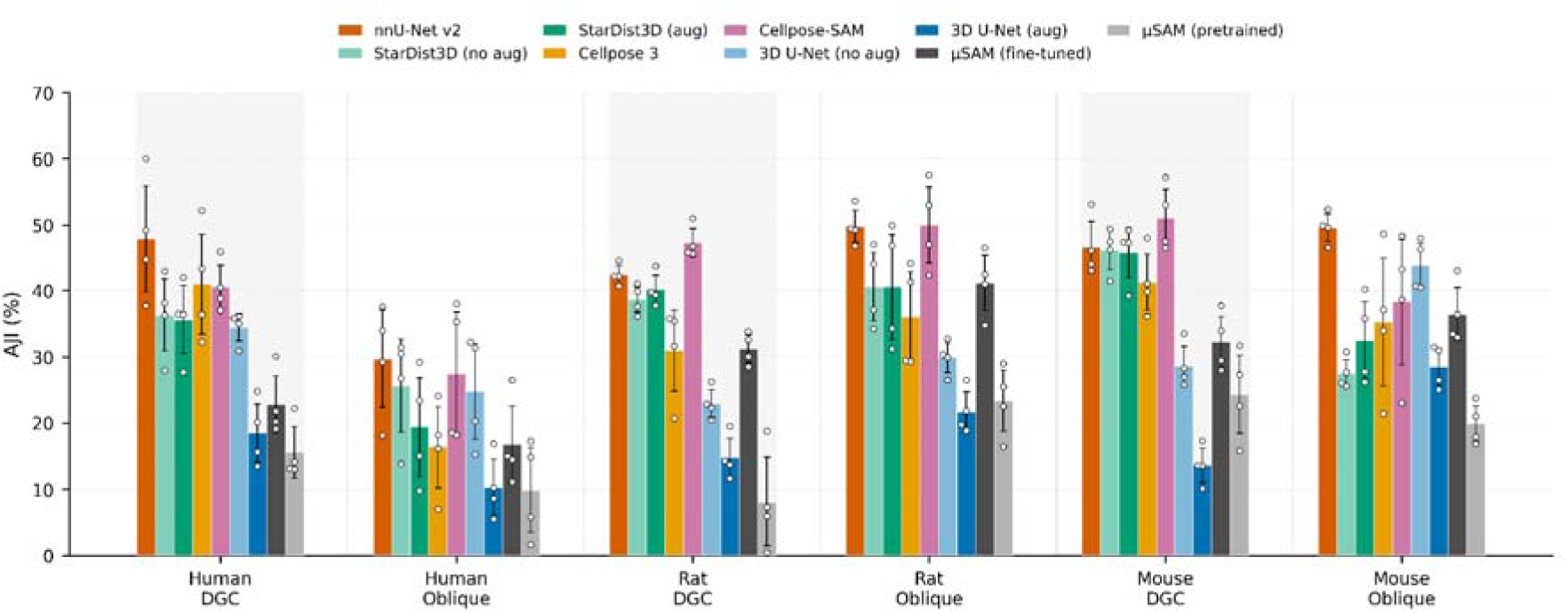
Within-domain segmentation performance (AJI, %) across all six species–modality combinations. Bars show the mean and error bars the standard deviation over the four test volumes of each dataset (n = 4); dots show the individual test volumes. For StarDist3D and 3D U-Net, the lighter bar is the model trained without augmentation.

nnU-Net v2 achieved the highest AJI on three of six datasets (human DGC, human oblique and mouse oblique), with values ranging from 29.73 ± 7.35 to 49.80 ± 2.44, and the highest mean AJI over all test volumes (44.4%). Cellpose-SAM achieved the highest AJI on the other three datasets (rat DGC 47.31 ± 2.18, rat oblique 50.01 ± 5.78 and mouse DGC 51.09 ± 4.34; mean 42.5%) and exceeded Cellpose on five of six datasets (Cellpose mean 33.5%). In the pooled comparison, nnU-Net v2 and Cellpose-SAM did not differ significantly (adjusted p = 1), and each was significantly better than every other model after Bonferroni correction (adjusted p ≤ 5 × 10⁻³).

Post-processing tuned on the validation data changed the AJI of nnU-Net v2 by −0.3 to +4.3 points and increased its object-level F1 by 4–20 points, mainly by removing small false-positive fragments (Supplementary Table S9). StarDist3D, Cellpose, and fine-tuned micro-SAM formed an intermediate group, while 3D U-Net with augmentation and pretrained micro-SAM showed the weakest performance. Based on this within-domain evaluation, nnU-Net v2 was selected for the subsequent cross-modality and cross-species transfer analyses.

Model behaviour differed across segmentation paradigms. nnU-Net v2 favoured recall over precision on three datasets and precision over recall on the other three, and StarDist3D produced balanced object-level precision and recall. Cellpose showed high pixel-level precision but low object-level precision, consistent with difficulties in separating instances under gradient-contrast imaging. Cellpose-SAM showed the same pattern (pixel-level precision 55.8–90.2%, object-level precision 8.6–43.7%) at a higher overall accuracy. Pretrained micro-SAM performed poorly in the zero-shot setting, while fine-tuning improved results but did not consistently reach the strongest supervised models. Automatic prompt generation (APG) instead of AIS changed the AJI of fine-tuned micro-SAM by +0.2 points on average (range −2.1 to +1.6 points across datasets; Supplementary Table S10). The two most accurate methods were also the slowest at inference: nnU-Net v2 with test-time augmentation needed 64 s and Cellpose-SAM 73 s per DGC test volume, compared with 3–23 s for the other methods, and Cellpose-SAM has 305 million parameters, about seven times more than nnU-Net v2 (Table 2).

**Table 2.** Computational requirements of the evaluated methods on one NVIDIA RTX A5000 GPU (24 GB). Estimated training time: measured time per training iteration multiplied by the number of training iterations of the released models (range over the models; validation not included; the upper nnU-Net v2 values belong to the human DGC model, planned with batch size 6 instead of 2). Inference time: per rat DGC test volume (64 × 964 × 1292 voxels), mean ± SD over four volumes, from the loaded image to the final instances (nnU-Net v2 with test-time augmentation; post-processing included). Peak GPU memory: maximum allocated by the deep-learning framework. Details in Supplementary Tables S11a and S11b.

| **Method** | **Parameters (M)** | **Estimated training time per model (h)** | **Peak GPU memory, training (GB)** | **Inference time per DGC volume (s)** | **Peak GPU memory, inference (GB)** |
|---|---|---|---|---|---|
| nnU-Net v2 | 44.7 | 14–40 | 4.4–12.3 | 63.8 ± 0.2 | 5.7 |
| 3D U-Net | 5.7 | 1.3–4.0 | 18.7 | 4.0 ± 0.1 | 3.9 |
| StarDist3D | 1.2 | 3.2 | 2.1 | 3.2 ± 0.8 | 2.6 |
| micro-SAM | 103.3 | 6–17 | 16.1 | 22.9 ± 0.2 | 3.0 |
| Cellpose 3 | 6.6 | 0.7–1.0 | 2.1 | 19.8 ± 1.5 | 0.5 |
| **Cellpose-SAM** | 304.6 | 3.6–8.7 | 8.4 | 73.2 ± 1.8 | 1.5 |

Segmentation performance was also modality- and species-dependent. DGC generally supported higher accuracy than oblique illumination, particularly for human and mouse data, although rat oblique was an exception. Across all models, human oblique data yielded the lowest segmentation accuracy, coinciding with lower apparent neuron yield, higher morphological variability, and the directional contrast characteristics of oblique imaging in human cortical tissue.

### Cross-modality generalization

To assess how imaging modality affects model transferability, nnU-Net v2, selected from the within-domain evaluation, was trained on data from one modality and evaluated on the other, with no fine-tuning on the target domain. Additionally, models were trained on pooled single-modality data across all three species and tested on each species individually (see Table 3). The same experiments were repeated with Cellpose-SAM, which did not differ significantly from nnU-Net v2 within domain; it transferred less well, with a lower AJI in six of the eight transfer settings (Supplementary Table S12).

**Table 3.** Cross-modality and cross-species generalization (nnU-Net v2). All models tested without fine-tuning on the target domain. Values reported as mean ± SD (n = 4 test volumes). Object-level metrics computed at IoU threshold 0.5. mAP averaged over IoU thresholds 0.5–0.95 in steps of 0.05. "All Oblique" / "All DGC" = trained on pooled data from all three species within that modality. "Rat+Mouse" = trained on rodent data only, tested on human. Cross-modality models were trained on all three species of one modality (the same models as "All DGC" and "All Oblique" in Table 4). For transfer models, the AJI is followed by its percentage of the within-domain AJI. Precision, recall and the remaining pixel-level metrics are given in Supplementary Tables S7 and S8. Post-processing was tuned on the validation data of the training domain (Methods; Supplementary Table S9).

| **Test Dataset** | **Training** | **AJI** | **F1@0.5** | **Pixel F1** | **mAP** |
|  |  | (%) | (%) | (%) | (0.5:0.95) |
|---|---|---|---|---|---|
| **Oblique → DGC** |  |  |  |  |  |
| Human DGC | All Oblique | 27.20±3.80 (57%) | 23.27±12.07 | 43.80±5.17 | 6.63±4.18 |
| Rat DGC | All Oblique | 19.32±4.31 (46%) | 19.21±5.49 | 32.18±5.88 | 3.56±1.05 |
| Mouse DGC | All Oblique | 27.79±4.14 (60%) | 27.61±2.76 | 45.26±5.47 | 4.98±1.18 |
| **DGC → Oblique** |  |  |  |  |  |
| Human Oblique | All DGC | 35.78±7.59 (120%) | 29.66±12.95 | 55.72±5.78 | 8.79±4.99 |
| Rat Oblique | All DGC | 35.69±3.48 (72%) | 38.21±8.59 | 56.71±3.95 | 11.29±3.36 |
| Mouse Oblique | All DGC | 33.02±4.94 (67%) | 33.88±7.16 | 60.67±2.70 | 8.79±2.22 |
| **Cross-species** |  |  |  |  |  |
| Human DGC | Rat+Mouse DGC | 40.97±7.01 (86%) | 40.70±15.69 | 59.54±7.19 | 13.89±5.34 |
| Human Oblique | Rat+Mouse Oblique | 24.97±8.95 (84%) | 24.62±14.71 | 41.62±10.63 | 6.91±2.97 |

### Oblique-to-DGC transfer

Models trained exclusively on oblique data and tested on DGC reached AJI 27.20 ± 3.80 (human), 19.32 ± 4.31 (rat) and 27.79 ± 4.14 (mouse), that is, 46–60% of the within-domain AJI. Object-level F1 was 19.21–27.61%. Pixel precision remained high (77.28 ± 4.00 to 90.97 ± 2.69), but pixel recall was low (19.79 ± 4.40 to 30.85 ± 5.13): the models detected only part of each soma and missed many somata.

### DGC-to-oblique transfer

Models trained on DGC data and tested on oblique achieved moderate performance: rat oblique AJI 35.69 ± 3.48, mouse oblique 33.02 ± 4.94, human oblique 35.78 ± 7.59, retaining 72% and 67% of within-domain accuracy for rat and mouse. On rat oblique, pixel recall reached 91.99 ± 3.10, so the DGC-trained model covered most annotated soma voxels in oblique images, although object-level recall at IoU 0.5 was only 43.18 ± 8.14 (Supplementary Table S7). On human oblique, the DGC-trained model exceeded both the within-domain model (AJI 29.73 ± 7.35) and the rodent-only oblique model (AJI 24.97 ± 8.95), suggesting that DGC training data provided more transferable features than within-modality cross-species data for this particularly difficult target domain.

### Transfer asymmetry

Transfer was asymmetric: DGC-trained models retained 67–120% of the within-domain AJI on oblique data, and oblique-trained models 46–60% on DGC data. Matching the lateral pixel size at inference improved AJI in some target datasets and reduced it in others, providing no consistent benefit across datasets, and the asymmetry persisted (Supplementary Table S6). Annotated somata extend over a similar number of slices in both modalities (mean 9.7–14.7 slices), so stack depth is also an unlikely explanation. We hypothesize that the asymmetry reflects the different contrast formation of the two modalities.

### Cross-species generalization to human tissue

Cross-species transfer was evaluated by training *nnU-Net* v2 on rat and mouse data and testing on human tissue, as human neuronal data are the most difficult to obtain and represent the most likely real-world scenario requiring cross-species generalization (Table 3, cross-species section).

Training on pooled rat and mouse DGC data and testing on human DGC yielded AJI 40.97 ± 7.01, compared with 47.91 ± 8.08 for within-domain human DGC training — a decrease of approximately 15%. Object-level recall remained moderate (50.78 ± 19.81), but precision dropped substantially (34.06 ± 13.12). For human oblique, the cross-species model achieved AJI 24.97 ± 8.95, below the within-domain baseline (29.73 ± 7.35), indicating that for this particularly difficult combination, modality-specific challenges dominated over species differences.

### Mixed-modality and mixed-species training

To evaluate whether pooling data across species and modalities improves segmentation, *nnU-Net* v2 was trained under three additional conditions: all species within one modality (all DGC, all oblique), and all species across both modalities (all DGC and oblique).

### Within-modality pooling across species

Training on all three species within DGC improved performance on human DGC (AJI 50.96 ± 8.91 vs. 47.91 ± 8.08 within-domain) and rat DGC (AJI 47.66 ± 4.20 vs. 42.44 ± 1.39), while mouse DGC remained comparable (AJI 47.06 ± 5.15 vs. 46.58 ± 3.95). Because pooling changed both the species composition and the amount of training data (90 instead of 30 training stacks), these gains (+3.05 AJI points on human DGC, +5.22 on rat DGC and +0.48 on mouse DGC) cannot be attributed to either factor alone.

For oblique data, pooling across species improved human oblique (AJI 33.14 ± 6.33 vs. 29.73 ± 7.35) and mouse oblique (51.27 ± 4.26 vs. 49.61 ± 2.06), while rat oblique remained comparable (48.97 ± 1.08 vs. 49.80 ± 2.44).

### Cross-modality pooling

Training on all species and both modalities produced mixed results. For DGC test data, performance was similar to or slightly below that of the all-DGC model: human DGC AJI 49.61 ± 8.26 vs. 50.96 ± 8.91, rat DGC 48.12 ± 1.09 vs. 47.66 ± 4.20, mouse DGC 44.40 ± 5.42 vs. 47.06 ± 5.15. For oblique test data, human oblique improved substantially (AJI 36.87 ± 5.54 vs. 29.73 ± 7.35 within-domain), whereas rat oblique (48.70 ± 2.48 vs. 49.80 ± 2.44) and mouse oblique (51.23 ± 6.17 vs. 49.61 ± 2.06) changed little.

Species-specific cross-modality pooling (human DGC + human oblique) improved human oblique performance (AJI 31.67 ± 7.86 vs. 29.73 ± 7.35 within-domain, +7% relative) without reducing human DGC accuracy (49.07 ± 7.65 vs. 47.91 ± 8.08). The improvement on human oblique was smaller than that achieved by the full mixed-species, mixed-modality model (AJI 36.87 ± 5.54), indicating that data from other species add to the benefit of a second modality on this difficult target domain.

### Summary

Within-modality cross-species pooling improved or maintained performance on all six datasets (98–112% of the within-domain AJI) and was the most consistent strategy. Cross-modality pooling was beneficial primarily for data-scarce conditions (human oblique, +24% relative improvement) but did not improve DGC data beyond the all-DGC model, where within-modality data were already sufficient. These findings indicate that, within the present study, modality-specific training with cross-species pooling provided the most robust trade-off between accuracy and generalization. Full results are reported in Table 4. Cellpose-SAM, trained and tested in the same transfer and pooling experiments, generalized less well than nnU-Net v2 (Supplementary Table S12): its AJI was lower in 17 of the 22 settings, by up to 18.5 percentage points, and higher in the other five by at most 1.5 points. On average, its transferred models retained 58% and its pooled models 91% of the AJI of the within-domain Cellpose-SAM models, compared with 74% and 106% for nnU-Net v2.

**Table 4.** Mixed-modality and mixed-species training (*nnU-Net* v2). "All DGC"/"All Oblique" = pooled across all three species within one modality. "All DGC+Obl." = pooled across all species and both modalities. "Human DGC+Obl." = human data pooled across both modalities. Values: mean ± SD (n = 4). Object-level metrics computed at IoU threshold 0.5. mAP averaged over IoU thresholds 0.5–0.95 in steps of 0.05. Precision, recall and the remaining pixel-level metrics are given in Supplementary Table S8. Post-processing was tuned on the validation data of the training domain (Methods; Supplementary Table S9).

| **Test Dataset** | **Training** | **AJI** | **F1@0.5** | **Pixel F1** | **mAP** |
|  |  | (%) | (%) | (%) | (0.5:0.95) |
|---|---|---|---|---|---|
| **Within-modality pooling: All DGC** |  |  |  |  |  |
| Human DGC | All DGC | 50.96±8.91 | 62.54±15.86 | 70.28±5.95 | 26.73±10.97 |
| Rat DGC | All DGC | 47.66±4.20 | 58.40±2.14 | 67.19±4.62 | 25.00±2.06 |
| Mouse DGC | All DGC | 47.06±5.15 | 55.56±7.42 | 72.51±2.43 | 21.21±6.39 |
| **Within-modality pooling: All Oblique** |  |  |  |  |  |
| Human Oblique | All Oblique | 33.14±6.33 | 29.27±14.01 | 51.24±4.81 | 11.78±4.34 |
| Rat Oblique | All Oblique | 48.97±1.08 | 65.48±3.26 | 68.30±2.25 | 22.00±4.38 |
| Mouse Oblique | All Oblique | 51.27±4.26 | 69.30±8.84 | 70.65±4.62 | 25.25±6.82 |
| **Cross-modality pooling: All DGC + Oblique** |  |  |  |  |  |
| Human DGC | All DGC+Obl. | 49.61±8.26 | 63.99±15.30 | 69.12±7.08 | 25.37±7.84 |
| Rat DGC | All DGC+Obl. | 48.12±1.09 | 57.38±1.60 | 66.57±2.05 | 24.98±1.92 |
| Mouse DGC | All DGC+Obl. | 44.40±5.42 | 52.94±10.18 | 72.90±2.10 | 20.00±7.56 |
| Human Oblique | All DGC+Obl. | 36.87±5.54 | 35.33±9.50 | 54.49±4.82 | 13.76±3.14 |
| Rat Oblique | All DGC+Obl. | 48.70±2.48 | 64.41±4.73 | 67.97±3.75 | 20.82±4.69 |
| Mouse Oblique | All DGC+Obl. | 51.23±6.17 | 67.18±19.20 | 70.29±6.98 | 24.55±8.50 |
| **Human cross-modality pooling** |  |  |  |  |  |
| Human DGC | Human DGC+Obl. | 49.07±7.65 | 61.71±7.29 | 68.83±4.94 | 19.98±6.64 |
| Human Oblique | Human DGC+Obl. | 31.67±7.86 | 29.28±18.30 | 49.83±7.58 | 9.98±5.87 |

### Depth-dependent error analysis

#### Within-object z-profile analysis

Across all six datasets, 28 of 54 model–dataset combinations showed statistically significant (p < 0.001) reductions in Dice at object boundaries compared with central regions, and 37 of 54 reached p < 0.05 (see Methods for zone definitions and statistical tests). The effect was strongest and most consistent for Cellpose-SAM, *nnU-Net* v2, *Cellpose*, and *StarDist3D* (see Figure 5).

**Figure 5.**
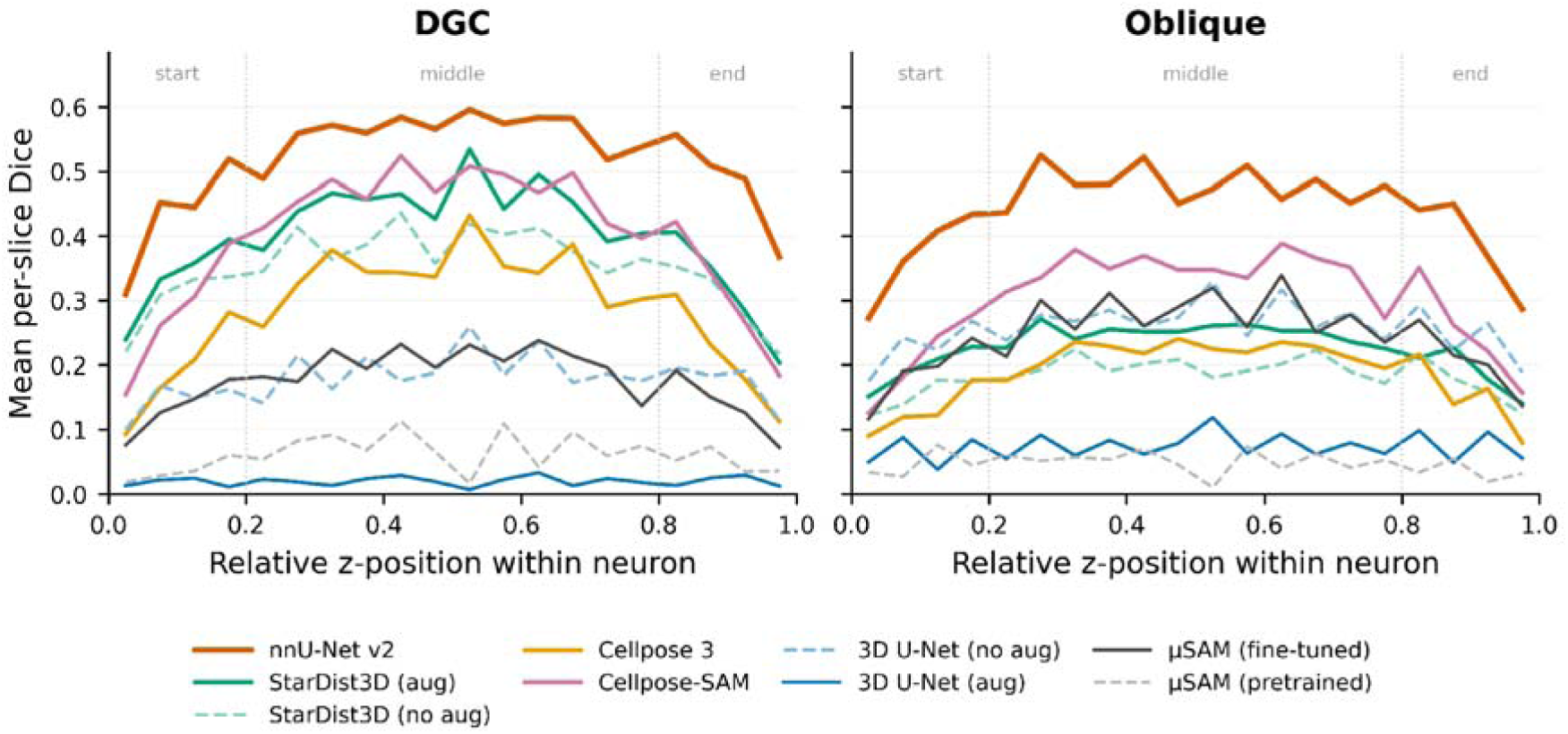
Mean per-slice Dice coefficient as a function of relative z-position within individual neurons, averaged across three species per modality. Each GT neuron was divided into start (*z_rel* ≤ 0.2), middle (0.2 < z_rel < 0.8), and end (z_rel ≥ 0.8) zones. Unmatched slices were assigned Dice = 0. Dice was averaged over all neuron slices in each z-bin of each dataset and then over the three species of a modality; lines show these means. The characteristic inverted-U profile, higher Dice in central slices, lower at axial boundaries, was most pronounced for nnU-Net v2 (drop +0.11 to +0.13), Cellpose (+0.09 to +0.16), Cellpose-SAM (+0.14 to +0.20), and StarDist3D with augmentation (+0.06 to +0.14). Models with near-zero baseline performance (3D U-Net with augmentation, micro-SAM pretrained) showed negligible zonal variation (drop ≤ 0.03), as overall Dice was too low for boundary effects to manifest.

For nnU-Net v2, boundary degradation was significant on five of six datasets (p < 0.001); on human oblique, the dataset with the lowest overall Dice, it did not reach significance (p = 0.07). The mean Dice drop from middle to edge ranged from 0.055 (human oblique) to 0.143 (rat DGC). On rat oblique, middle Dice was 0.681 compared with 0.492 at start and 0.586 at end. On mouse DGC, middle Dice was 0.519 versus 0.380 at start and 0.426 at end.

*Cellpose* showed significant boundary degradation on all six datasets (p < 0.01), particularly on DGC data, where the Dice drop exceeded 0.12 across all species. On mouse DGC, middle Dice of 0.393 dropped to 0.230 at start and 0.233 at end. Cellpose-SAM showed the largest boundary degradation of all models, significant on all six datasets (p < 0.001), with mean Dice drops from middle to edge of 0.085 (human oblique) to 0.267 (rat DGC); on rat DGC, middle Dice of 0.593 dropped to 0.319 at start and 0.331 at end.

*StarDist3D* (augmented) reached significance on five of six datasets. The largest drop was observed on rat DGC (middle 0.563 vs. start 0.360 and end 0.328, p = 6.8 × 10□¹□). The exception was human oblique, where overall Dice was too low to detect a significant zonal effect (middle 0.129, p = 0.31).

3D *U-Net* and *micro-SAM* (pretrained) showed weaker or non-significant zonal effects, precluded in part by near-zero overall Dice (augmented *U-Net*) or insufficient matched pairs (*micro-SAM* pretrained).

### Boundary-relaxed evaluation

Boundary-relaxed evaluation (see Methods) increased pixel-level Dice and precision for all models and datasets; because the relaxation only removes false positives, these metrics cannot decrease.

Averaged per dataset, nnU-Net v2 showed Dice increases of +0.011 to +0.044 and precision increases of +0.039 to +0.081; 16–39% of its false-positive voxels lay within ±1 slice of the annotated somata along z. StarDist3D showed comparable increases (+0.007 to +0.038 Dice, +0.018 to +0.081 precision), and 3D U-Net without augmentation +0.016 to +0.032 Dice. Part of the false-positive volume of all models therefore lies directly above or below the annotated somata, where the axial boundary is least certain.

Together, these results suggest that segmentation degradation near z-extremities is not solely model-driven and is at least partly associated with reduced optical contrast, increased annotation ambiguity, and truncation effects at axial boundaries.

### Failure mode analysis

To characterize segmentation errors beyond aggregate metrics, each ground truth and predicted object was assigned to a failure mode category based on IoU-based matching outcomes. This analysis was restricted to within-domain models (trained and tested on the same species–modality combination) and aggregated across all six datasets (Supplementary Tables S4a and S4b; Figure 8). Representative examples for all six datasets are shown in Figures 6 and 7.

**Figure 6.**
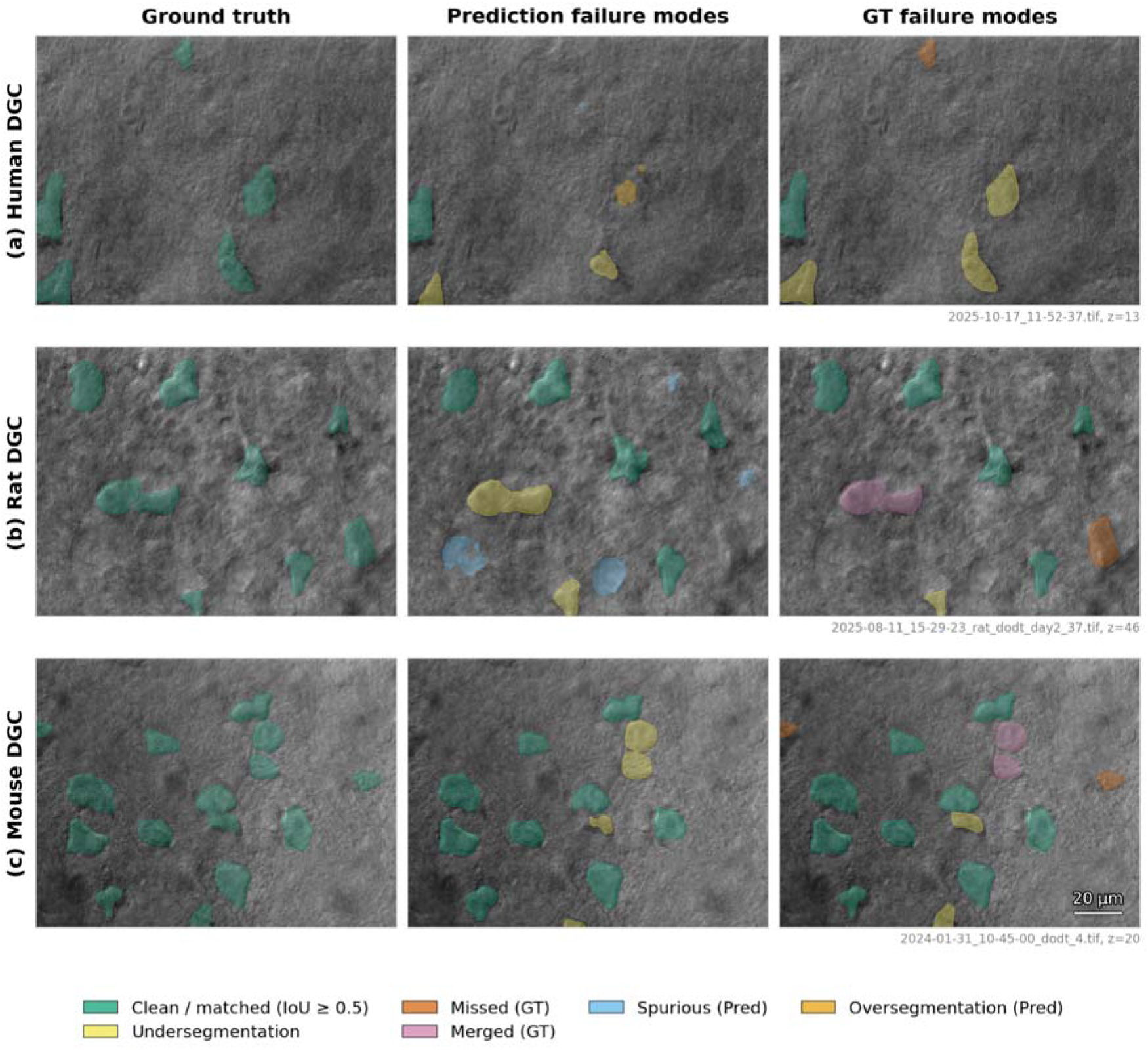
Representative segmentation outcomes and failure modes of nnU-Net v2 on DGC data. Test sets of (a) human, (b) rat and (c) mouse tissue. Left: ground truth annotations (bluish-green overlay) on the raw image, displayed without contrast adjustment. Middle: prediction-perspective failure modes: matched (bluish green), oversegmentation (orange), undersegmentation (yellow), spurious (sky blue). Right: GT-perspective failure modes: clean (bluish green), undersegmentation (yellow), missed (vermillion), merged (reddish purple), split (blue). Categories were determined on the displayed slice with the rules of the 3D analysis (Methods); the boundary category requires the full z-extent of a soma and is not shown. File name and slice index are given below each row. Scale bar (top left image), 20 µm; all images are shown at the same scale. Not all categories may be present in a single representative slice. Contours highlight instance boundaries.

**Figure 7.**
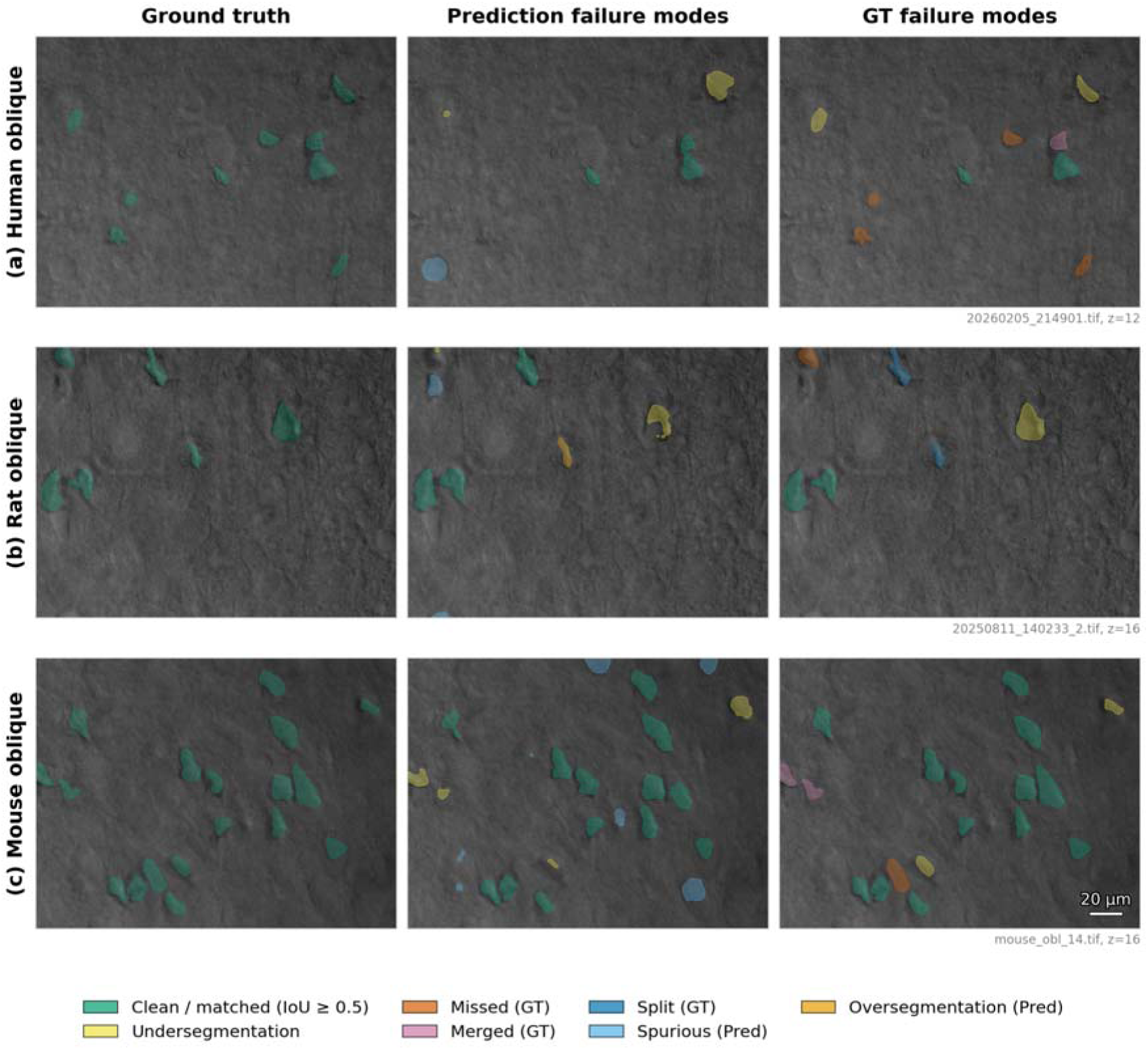
Representative segmentation outcomes and failure modes of nnU-Net v2 on oblique illumination data. Test sets of (a) human, (b) rat and (c) mouse tissue. Left: ground truth annotations (bluish-green overlay) on the raw image, displayed without contrast adjustment. Middle: prediction-perspective failure modes: matched (bluish green), oversegmentation (orange), undersegmentation (yellow), spurious (sky blue). Right: GT-perspective failure modes: clean (bluish green), undersegmentation (yellow), missed (vermillion), merged (reddish purple), split (blue). Categories were determined on the displayed slice with the rules of the 3D analysis (Methods); the boundary category requires the full z-extent of a soma and is not shown. File name and slice index are given below each row. Scale bar (top left image), 20 µm; all images are shown at the same scale. Not all categories may be present in a single representative slice. Contours highlight instance boundaries.

**Figure 8.**
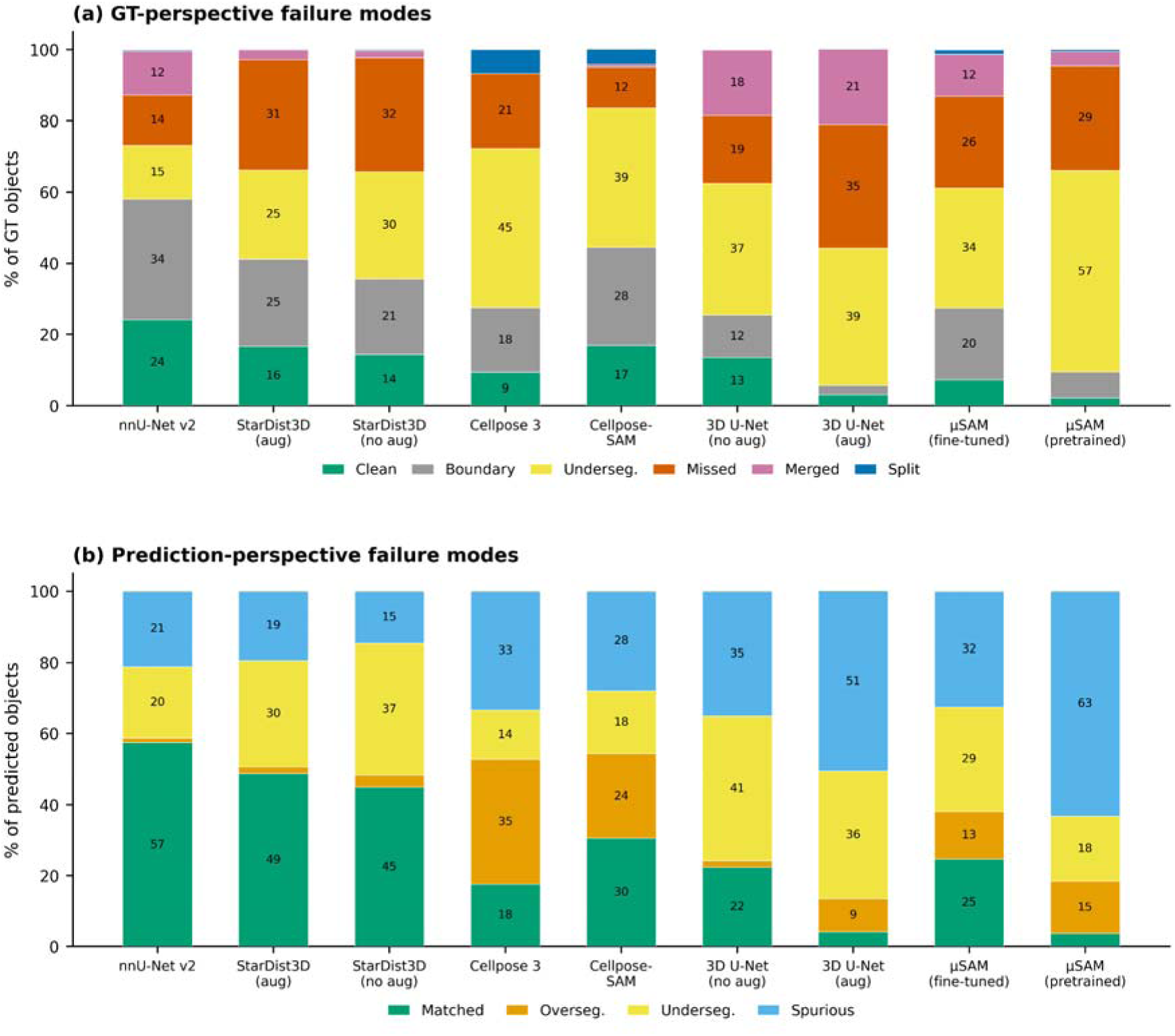
Distribution of failure mode categories across models. (a) GT-perspective: proportion of ground truth objects assigned to each failure mode category (n = 588 per model). (b) Prediction-perspective: proportion of predicted objects assigned to each category. Category definitions are given in Methods. Numbers inside segments indicate percentage (shown for segments >8%). Note the large variation in total prediction count across models (Supplementary Tables S4a and S4b).

From the ground truth perspective (n = 588 neurons per model), undersegmentation where a neuron is detected but only partially reconstructed was the dominant failure mode for most models (15.1–56.8% of GT objects). Although *nnU-Net* v2 achieved the highest clean detection rate (24.0%) and a low missed rate (14.1%), it showed the highest merging rate among specialized models (12.4%). In a separate shared-component analysis (Methods), 13.2% of annotated somata touched another soma (Supplementary Table S5), and on the test volumes nnU-Net v2 merged 57% of touching somata with a neighbour, compared with 7% of the others. *StarDist3D* achieved 14.3–16.5% clean detections with negligible merging (2.0–2.7%) but the highest missed rate among specialized models (31.0–32.0%). *Cellpose* showed zero merging but the highest undersegmentation among non-baseline models (44.9%). Cellpose-SAM had the lowest missed rate (11.6%) and almost no merging (0.7%) but, like Cellpose, reconstructed many somata only partially (undersegmentation 39.1%).

From the prediction perspective, apart from pretrained micro-SAM (63.2%), 3D U-Net models produced the largest share of spurious predictions (35–51%); with the original post-processing, 82–88% of their 14,207– 30,419 predicted objects were spurious. Cellpose predictions were dominated by oversegmentation fragments (35.1%) and spurious detections (33.4%); Cellpose-SAM produced fewer of both (23.8% and 28.0%) and more matched predictions (30.5% vs. 17.6%). nnU-Net v2 had the highest share of matched predictions (57.4%), with few oversegmentation fragments (1.3%) and 21.2% spurious detections, followed by StarDist3D (45–49% matched, 15–19% spurious). The dominant failure modes of nnU-Net v2 differed between datasets (Figures 6 and 7): missed somata dominated in human oblique data (53% of annotated somata), merges in mouse DGC data (22%), where touching somata are most frequent, and boundary errors, in which a matched soma loses voxels mainly in its first and last slices, in rat data (38% in DGC, 48% in oblique data).

## Discussion

Human cortical tissue is inherently scarce, clinically limited, and highly variable, making large annotated human datasets unlikely in many experimental settings. In this context, the finding that rodent-trained models retained substantial performance on human DGC data is important because it suggests that cross-species training can partially compensate for limited human data. Human oblique illumination represented the most challenging domain in this study. The neurons in the human brain are larger and morphologically more variable than those in the rodent brain, leading to lower neuron density in human tissue samples. Importantly, our results show that pooled training across species and modalities improved the performance of nnU-Net v2 in this setting, offering a possible solution when only heterogeneous training data is available. For practical workflows, model performance on scarce human data may be improved by first obtaining annotated rodent DGC data and then pooling them with available human annotations.

Whether automated segmentation is useful on human tissue depends on the task, since locating a soma tolerates more error than delineating its precise boundary for morphometry. On human DGC, predictions were accurate enough to use as a starting point that annotators correct rather than redraw (a semi-automated workflow), reducing manual effort. On human oblique, predictions were too inaccurate for boundary measurements but can still help locate cells, supporting coarse localization. Localization of this kind is already sufficient for multi-cell patch-clamp targeting, whether automated or manual, where the aim is to probe connectivity between neurons: it does not recover exact soma shape, but it provides the relative spatial arrangement of nearby cells needed to select and approach candidate pairs. For accurate morphometry, automated results should therefore be treated as initializations to be refined, not final outputs.

These observations are consistent with the broader literature on human neurobiology and cross-domain biomedical imaging. The structural and physiological distinctiveness of human cortical pyramidal neurons relative to their rodent counterparts, including increased somatic size, expanded dendritic arborization, and substantial inter-individual variability, has been extensively documented^28^, whereas large-scale morpho-electric reference datasets are well established for rodent cortex through systematic patch-clamp and reconstruction pipelines^23^. These factors jointly contribute to the lower apparent neuronal density and higher morphological heterogeneity observed in our human dataset. The chronic scarcity of annotated human neuronal data is similarly well established, as access depends on resected surgical tissue obtained under tightly constrained clinical and ethical conditions^24^. The strategy of pooling heterogeneous source domains to compensate for target-domain scarcity has previously demonstrated benefits in biomedical image segmentation, where models trained on diverse multi-source data have achieved improved generalization to underrepresented populations and acquisition conditions^8,16,29^. Our finding that rodent-trained models transferred substantial performance to human tissue extends this principle to label-free volumetric microscopy and supports collaborative, multi-laboratory data sharing as a practical route toward more robust segmentation in clinically constrained domains.

In this study, we show that imaging modality has a major influence on the achievable quality of automated 3D neuron segmentation in label-free microscopy. We found that DGC achieved higher segmentation accuracy across models and species than oblique illumination, particularly in human and mouse tissue, and enabled substantially deeper tissue penetration. Oblique illumination can provide visually useful edge contrast for manual neuron identification despite its lower overall signal-to-noise characteristics, and remains widely used in visually guided electrophysiology. The decision should therefore weigh experimental requirements against computational tractability: if downstream analysis depends strongly on automated segmentation, DGC data will often provide more reliable results, particularly for human and mouse tissue; if the experiment requires oblique illumination for functional reasons, reduced automated accuracy should be anticipated.

Several large-scale efforts have shaped the cell segmentation landscape, although each addresses a different slice of the problem space than the present work. In two dimensions, LIVECell provides ∼1.6 million annotated cells across eight cell types acquired with label-free phase-contrast imaging^30^, and TissueNet contains over one million paired nuclear and whole-cell annotations from multiplexed fluorescence imaging across six tissue types and six imaging platforms^16^. The Cell Tracking Challenge has established objective benchmarking standards over more than a decade across diverse laboratories and modalities, though focused primarily on 2D and 2D+t segmentation and tracking rather than volumetric instance segmentation^31^. In contrast, dedicated 3D benchmarks remain considerably scarcer: existing work has evaluated 3D instance segmentation algorithms exclusively on confocal fluorescence data from single biological systems^26^, and systematic comparative studies on label-free microscopy have been confined to 2D non-neuronal cell types^20^. The present study extends this body of work along three previously unaddressed axes simultaneously: label-free 3D imaging, multi-species sampling that includes human cortical tissue, and systematic cross-modality and cross-species generalization analysis. Beyond its methodological contribution, the work targets a narrow but technically demanding subfield of experimental neurobiology: visually guided patch-clamp electrophysiology in label-free acute brain slices. It is intended as both an open resource and practical guidance for laboratories adopting automated 3D segmentation in this setting.

The cross-modality experiments also revealed a pronounced asymmetry in how well models transfer between modalities. Models trained on DGC data generalized to oblique images better (67–120% of within-domain AJI) than models trained on oblique data generalized to DGC images (46–60%). Matching the lateral pixel size did not remove this asymmetry, and somata span a similar number of slices in both modalities; the richer structural contrast of DGC images is a more likely explanation, which remains to be tested. As a practical implication, if automated segmentation is a major downstream goal, DGC should be used instead of the oblique illumination technique whenever it is experimentally feasible.

This direction-dependent transfer behavior is a well-recognized property of domain shift in biomedical image analysis, where models often fail to generalize symmetrically between source and target modalities^11,25^. Comparable asymmetries have previously been reported for cross-scanner medical image segmentation, where transferability between domains was shown to depend on the direction of similarity^32^, and for cross-modality clinical segmentation challenges between MRI sequences^21^.

The ability to perform label-free 3D soma localization is particularly relevant for automated and image-guided patch-clamp workflows, where accurate soma localization is a prerequisite for robotic pipette targeting and trajectory planning^7,10^. Existing automated patch-clamp systems have successfully integrated computer-vision-based cell detection with robotic pipette control across both in vitro and in vivo settings^33,34^ but these implementations have largely operated on individual 2D image planes, relied on fluorescent labels for targeting, or addressed sparse cellular environments where simple detection heuristics suffice. In acute brain-slice preparations using label-free oblique illumination or DGC contrast, deep learning-based cell detection has only recently begun to be incorporated into robotic pipette control^9,10^, and even these systems have so far operated primarily in 2D. The 3D dataset and segmentation analyses presented here extend this line of work by enabling volumetric soma localization in native scattering tissue, a capability that is particularly relevant for multi-cell patch-clamp configurations in which the simultaneous recording from several nearby neurons is used to investigate local synaptic connectivity. In this setting, reliable knowledge of both the absolute three-dimensional position of each target soma and the relative spatial arrangement of candidate cell groups becomes essential for selecting putative synaptically connected pairs, planning collision-free pipette trajectories, and estimating intercellular distances. By systematically evaluating 3D instance segmentation across rodent and human label-free data, the present work provides a methodological foundation to extend automated and robotized patch-clamp pipelines beyond single-cell, targeting toward more demanding multi-cell connectivity studies in deep gradient-contrast preparations.

Several limitations of the present study should be acknowledged. Although the dataset comprises 240 volumetric stacks in total, each species–modality test condition included only 4 test volumes, limiting statistical power to detect small performance differences. Human data were inherently scarce due to the clinical and ethical constraints on tissue acquisition, and residual ground-truth uncertainty remains unavoidable because neuronal boundaries in label-free gradient-contrast microscopy are intrinsically ambiguous, even after multi-stage annotator review^35^. Segmentation quality also decreased at axial soma boundaries, indicating that z-boundary ambiguity remains a practical limitation for downstream morphometric measurements. Cross-domain evaluation was limited to nnU-Net v2 and Cellpose-SAM. The two modalities were not resampled to a common voxel grid for pooled training, although resampling at inference did not change transfer consistently. Instances of the semantic models (nnU-Net v2 and 3D U-Net) were obtained by connected-component analysis, which cannot separate touching somata; 13% of annotated somata touch a neighbour, and most nnU-Net v2 merges involve such somata. Explicit domain-adaptation methods were not evaluated. However, the DGC–oblique shift involves not only image appearance but also visibility depth, axial extent, and boundary ambiguity, which are not fully addressed by appearance-based translation alone. The pooling strategies evaluated here therefore represent a practical baseline for cross-domain use in experimental workflows. Because the split was performed at the stack level rather than the subject level, training and test sets may include stacks from the same individual, which limits the strength of within-species generalization claims. Cross-species transfer results, where training and test data come from entirely different species, are not affected by this limitation. Finally, this study focused on somata segmentation in acute brain slices, so generalization to other preparations, cell types, imaging systems, or experimental conditions remains to be established.

Despite these limitations, the present study provides a systematic benchmark for label-free 3D neuron segmentation across imaging modalities and species. By providing an annotated 3D label-free neuronal dataset from three species together with a cross-modality and cross-species benchmark, this work offers a community resource and a methodological basis for automated, human-tissue-compatible patch-clamp electrophysiology.

We presented an annotated 3D label-free neuronal imaging resource of rat, mouse and human tissue and demonstrated that neuron segmentation models can generalize across imaging modalities, species, and even human tissue without human-specific annotations. By integrating data from rat, mouse, and human cortex acquired using complementary label-free imaging modalities, we reveal principles governing the transferability of deep learning models across biological and technical domains. Among the evaluated approaches, nnU-Net v2 and Cellpose-SAM provided the most reliable performance across heterogeneous imaging conditions. These results extend beyond the immediate benchmark and have implications for the wider field of biomedical image analysis. First, rodent-trained nnU-Net v2 models reached 84–86% of the AJI of nnU-Net v2 models trained on human data of the same modality, without any human annotations, and cross-species pooling exceeded the within-domain human baseline, providing quantitative support for collaborative data sharing as a viable strategy in clinically constrained domains. Segmentation accuracy decreased at the axial ends of the somata for all evaluated architectures; whether this reflects axial sampling, image contrast or annotation uncertainty was not determined here. Second, cross-modality transfer between the two label-free modalities is asymmetric: models trained on DGC transfer to oblique data better than models trained on oblique data transfer to DGC. These findings establish a foundation for transferable, human-tissue-compatible 3D neuron segmentation. Together, the dataset, benchmark, trained models, and generalization analyses introduced here transform label-free 3D neuron segmentation from a fragmented, modality- and species-specific problem into a transferable and benchmarkable task. It provides data, trained models and code to move automated analysis and patch-clamp electrophysiology toward a routine application in human cortical tissue.

## Methods

### Study design and overview

This study was designed to investigate cross-modality and cross-species generalization of 3D neuronal soma segmentation in label-free microscopy. Segmentation performance was evaluated across oblique illumination and DGC imaging modalities using volumetric datasets derived from mouse, rat, and human brain tissue. Model generalization was assessed by systematically training and testing across imaging modalities and biological species.

### Dataset acquisition and experimental setting

The dataset consisted of 240 volumetric image stacks acquired using oblique illumination and DGC microscopy. The dataset included tissue from 5 mice, 5 rats, and 3 human patients. Table 1 details the specific subdivision of the dataset.

Image acquisition parameters were as follows. For oblique illumination, the lateral pixel size was 0.171 µm with a z-step of 1 µm, yielding a voxel size of 0.171 × 0.171 × 1.0 µm³. Images were acquired at 1280 × 960 pixels, corresponding to a field of view of approximately 0.22 × 0.16 mm. Stack depth ranged from 30 to 40 slices (30– 40 µm), reflecting the practical imaging depth of this modality. For DGC, the lateral pixel size was 0.115 µm with a z-step of 1 µm, yielding a voxel size of 0.115 × 0.115 × 1.0 µm³. Images were acquired at 1292 × 964 pixels, corresponding to a field of view of approximately 0.15 × 0.11 mm. Stack depth was 61–64 slices (61–64 µm). Both modalities used a 40× water immersion objective (0.8 NA); the difference in pixel size and field of view reflects different camera sensor configurations rather than different magnification.

### In vitro sample preparation

Participant recruitment and inclusion procedures complied with the conditions of the approved ethics licenses. Human subjects: Experiments were performed according to the Declaration of Helsinki with the approval of the University of Szeged Ethical Committee (ref. 75/2014). Written informed consent was obtained from all patients prior to surgery. For participant under 18 years of age, consent was obtained from a parent or legal guardian.

Human tissue slices were obtained from material that was necessarily removed to access deep-brain tumors in the right frontal lobe during surgery, after a written informed consent from all the patients (n = 1 female, n = 2 male, aged 37–60 years). Patients were not specifically recruited for this study and received no compensation. Anesthesia was induced with intravenous midazolam and fentanyl (0.03 mg/kg, 1–2 μg/kg, respectively). A bolus dose of propofol (1–2 mg/kg) was administered intravenously. To facilitate endotracheal intubation, the patient received 0.5 mg/kg rocuronium. After 120 s, the trachea was intubated and the patient was ventilated with a mixture of O2 and N2O at a ratio of 1:2. Anesthesia was maintained with sevoflurane at monitored anesthesia care (MAC) volume of 1.2–1.5. After surgical removing blocks of tissue were immediately immersed in icecold solution containing (in mM) 130 NaCl, 3.5 KCl, 1 NaH2PO4, 24NaHCO3, 1 CaCl2, 3 MgSO4, 10 d(+)-glucose, saturated with 95% O2 and 5% CO2. Slices were cut perpendicular to cortical layers at a thickness of 350 μm with a vibrating blade microtome (Microm HM 650 V, Thermo Fisher Scientific, Germany) and were incubated at room temperature for 1 h in the same solution. The artificial cerebrospinal fluid (aCSF) used during recordings was similar to the slicing solution, but it contained 3 mM CaCl and 1.5 mM MgSO4.

Animal experimentation: All experimental protocols and procedures were performed according to the European Communities Council Directives of 1986 (86/609/EEC) and 2003 (2003/65/CE) for animal research and were approved by the Ethics Committee of the University of Szeged. Acute brain slices were obtained from male Wistar rats n = 5 (P27–P48) or male wild-type C57BL/6J mice n = 5 (P22–P50). Animals were bred and maintained under standard conditions (12–12 h light-dark cycle; food and water available ad libitum). Animals were anesthetized with inhaled halothane, and after decapitation, tissue samples were collected from the somatosensory cortex.

All tissue slices were prepared at a thickness of 320 μm. Human tissue was cut perpendicular to the pia mater, while rodent brain tissues were sectioned coronally, using a vibrating blade microtome (Microm HM 650 V, Microm International GmbH, Germany), in an ice-cold solution containing (in mM): 75 sucrose, 84 NaCl, 2.5 KCl, 1 NaH2PO4, 25 NaHCO3, 0.5 CaCl2, 4 MgSO4, and 25 D-glucose, continuously saturated with 95% O2 and 5% CO2. The slices were then incubated for 30 min at 36°C in the same solution. Following this incubation, the bathing medium was gradually exchanged for a solution containing (in mM): 130 NaCl, 3.5 KCl, 1 NaH2PO4, 24 NaHCO3, 1 CaCl2, 3 MgSO4, and 10 D-glucose, also saturated with 95% O2 and 5% CO2, and the slices were maintained in this solution until they were used at room temperature (20 °C)^36^.

### Hardware setup

For the oblique setup we used a customized Olympus BX61 (Olympus, Japan) microscope with a 40× water immersion objective (Olympus, Japan), and a motorized Z-axis was used for imaging. Image acquisition was controlled using a custom MATLAB-based software developed by Femtonics Ltd. (Budapest, Hungary), integrated with the motorized Z-axis stage via direct API calls to enable automated volumetric stack acquisition. For the DGC setup, we used a customized LNscope platform microscope (Luigs and Neumann, Germany) equipped with a DGC illumination module. The system was fitted with a 40× water immersion objective (Olympus, Japan) and infrared LED transmitted light illumination optimized for unstained acute brain slices. Image acquisition was performed using *MATLAB R2025b* (MathWorks, USA) with the *Image Acquisition Toolbox*, enabling synchronized camera control and automated z-stack collection.

### Annotation protocol and ground truth generation

To generate reliable ground truth annotations, we implemented a multi-stage annotation protocol. Three independent annotators manually segmented neuronal cell bodies in 3D using the *Napari-nD-annotator* plugin^37^. Annotation proceeded in three rounds: (1) each annotator independently produced a complete set of volumetric instance masks; (2) each annotator reviewed and corrected the annotations of the other two annotators; (3) a second cross-review pass was performed to resolve remaining inconsistencies. Discrepancies were resolved by discussion among annotators. A final review by a domain specialist in neurobiology confirmed biological accuracy and resolved ambiguous cases. The final consensus annotations exhibited substantial morphological variability, with coefficients of variation (CV) of 15–55% across morphological descriptors, reflecting heterogeneity of visible neuronal morphology in gradient-contrast microscopy. Annotators segmented visible neuronal somata only. Partially truncated somata at volume boundaries were included when the majority of the visible boundary was present. Ambiguous objects were flagged and resolved during consensus review. No fixed quantitative inclusion threshold was applied.

### Segmentation models

Six segmentation architectures were evaluated, spanning four distinct paradigms for 3D instance segmentation: semantic segmentation with post-hoc instance separation (*3D U-Net*, *nnU-Net v2*), star-convex polygon prediction (*StarDist3D*), gradient flow–based instance segmentation (*Cellpose and Cellpose-SAM*), and foundation model adaptation (*μSAM = micro-SAM*). All models used the same stack-level train/validation/test partitions, although model-specific slice filtering was applied where required. Full training configurations are reported in Supplementary Table S1.

The *nnU-Net v2* framework^38^ was applied in its self-configuring *3d_fullres* mode, which automatically determines network topology, patch size, batch size, and resampling strategy based on dataset properties. A custom *splits_final.json* enforced the predefined train/validation split (fold 0 only) rather than the default 5-fold cross-validation. Training ran for 1000 epochs using the framework’s built-in augmentation pipeline. nnU-Net v2 was trained for binary foreground/background segmentation. All nnU-Net v2 datasets were converted with unit voxel spacing (1 × 1 × 1), so nnU-Net v2 did not resample the images and each modality was used on its native voxel grid. Inference used the official nnU-Net v2 predictor (sliding window with Gaussian weighting and mirroring test-time augmentation) and the checkpoint with the best validation pseudo-Dice. Instance labels were obtained from the predicted foreground probability by thresholding and 26-connected-component analysis, followed by the removal of small components (post-processing tuned on the validation data; see below). Connected-component analysis cannot separate somata whose predicted foreground regions touch, so adjacent somata can be merged (see Results).

A standard 3D *U-Net* implemented using the *pytorch-3dunet* framework^39^, served as the supervised volumetric baseline. The network consisted of an encoder-decoder architecture with depth 4, 16 base filters, spatial dropout (rate 0.20), and transposed convolution up sampling. The model was trained with binary cross-entropy and Dice loss on foreground/background labels^40^. Instance labels were obtained from the predicted foreground probability by thresholding and 6-connected component analysis, followed by the same validation-tuned post-processing as for nnU-Net v2 (see below). Training used patch size (32, 256, 256), batch size 8, initial learning rate 3 × 10 with stepwise decay (factor 0.5 every 500 steps) and early stopping with patience 40 epochs on validation Dice. Two augmentation conditions were evaluated: no augmentation (*NO_AUG*) and light augmentation (*LIGHT_AUG*).

*StarDist3D*^41^ was trained with 128 rays for star-convex polygon prediction. The network used encoder depth 2 with patch size (12, 96, 96) and batch size 20. Training ran for 400 epochs with initial learning rate 3 × 10 and stepwise decay (factor 0.5 every 700 steps). Best weights were selected by validation Dice evaluated every 5 epochs. Two augmentation conditions were evaluated, the same as above (*NO_AUG* and *LIGHT_AUG*).

The *micro-SAM* framework^42^ was evaluated in two conditions: pretrained and fine-tuned. Both used the *ViT-B* backbone with light microscopy weights (*vit_b_lm*) and automatic instance segmentation mode. For fine-tuning, the SAM encoder and mask decoder were trained for 100 epochs (learning rate 1 × 10, early stopping patience 15, 10 objects per batch, patch size 768 × 768). The UNETR-style instance segmentation decoder was trained jointly with them (standard micro-SAM training with a segmentation decoder) and was used for automatic instance segmentation; the optional additional stage that trains only the decoder on the frozen encoder was not used. Slices with fewer than 2 annotated instances were excluded from the training slices and from the validation slices used for early stopping. Inference was performed slice-by-slice with inter-slice instance linking (gap closing = 2 slices, minimum z-extent = 2 slices) for 3D assembly. In addition, automatic prompt generation (APG; micro-sam 1.7.5, default parameters) was evaluated with the fine-tuned models in the same 3D procedure (Supplementary Table S10).

*Cellpose* 3.0.11 was trained using a chunk-based command-line pipeline. 3D stacks were first sliced into 2D images; slices with fewer than 3 annotated instances were excluded. This higher threshold relative to *micro-SAM* (minimum 2 instances) was necessary because slices containing only one or two somata produced excessively noisy gradient flow targets during *Cellpose* training, degrading chunk-level convergence. Every stack was annotated completely (Annotation protocol and ground truth generation); this slice selection applied only to the 2D training slices and to the validation slices used to compute the validation loss (also for Cellpose-SAM and micro-SAM), and all reported metrics were computed on complete volumes. The resulting 2D slices were divided into chunks of 400 images, and training was invoked sequentially with the output of each chunk serving as the pretrained model for the next (initial model: cyto3). Training used 500 total epochs, learning rate 0.2, and the framework’s built-in augmentation. For 3D inference, slice-by-slice prediction was performed with *do_3D=False and stitch_threshold=0.5*, appropriate for the z-anisotropy of the present data (1 µm z-step; 8.7× for DGC and 5.8× for oblique illumination).

*Cellpose-SAM*^43^ predicts the Cellpose flow fields with the image encoder of the Segment Anything Model (ViT-L). The pretrained model (cellpose 4.0.5, “cpsam”) was fine-tuned with all parameters trainable on the same 2D slices as Cellpose (at least 3 annotated instances per slice), using the defaults of the Cellpose 4 training procedure: 100 epochs, AdamW optimizer (learning rate 1 × 10, weight decay 0.1), 256 × 256 patches and the built-in augmentation; the final model was used. 3D inference followed the Cellpose protocol above (do_3D=False, stitch_threshold=0.5; Supplementary Table S1c).

For the two semantic models (3D U-Net and nnU-Net v2), the probability threshold (0.3–0.7), the minimum component volume (1–60,000 voxels) and the minimum z-extent (1–6 slices) were selected for each trained model by the highest mean AJI on the validation volumes of its training data and applied unchanged to the test volumes; transfer experiments used the setting of the source-domain model (Supplementary Table S9). The probability and non-maximum-suppression thresholds of StarDist3D were optimized on the validation data with the standard StarDist procedure, and Cellpose, Cellpose-SAM and micro-SAM used the fixed settings given above. All post-processing parameters were fixed before test-set evaluation (Supplementary Table S1).

### Preprocessing and data augmentation

Intensity normalization was model-specific (Supplementary Tables S1a–c). For 3D U-Net and StarDist3D, each volume was scaled linearly so that its 1st and 99.8th intensity percentiles mapped to 0 and 1; values outside this range were not clipped. micro-SAM mapped the same percentiles of each volume to 0 and 255, with clipping to the 8-bit range. Cellpose and Cellpose-SAM used the Cellpose default, which maps the 1st and 99th percentiles to 0 and 1, computed for each 2D slice, except at Cellpose-SAM inference, where the default of Cellpose 4 for stitched 3D inference computes them over the whole volume. nnU-Net v2 used its self-configured per-volume z-score normalization.

Data augmentation was evaluated in two conditions for *StarDist3D* and 3D *U-Net*: *NO_AUG* and *LIGHT_AUG. The LIGHT_AUG protocol comprised XY flips, 90° in-plane rotations, intensity scaling (range 0.85–1.15, p = 0.5), intensity shift (range −0.05 to +0.05, p = 0.5), gamma correction (range 0.9–1.1, p = 0.5), and additive Gaussian noise (*σ *= 0.005–0.02, p = 0.3). All intensity-based transforms were gated by per-sample probability to prevent destabilization of models with intensity-sensitive loss functions. Cellpose, Cellpose-SAM and nnU-Net v2 used their respective built-in augmentation pipelines; micro-SAM* used the framework’s default training-time augmentations.

The augmentation pipeline was implemented in pure *NumPy*/*SciPy* without framework dependencies, ensuring identical behavior across *StarDist3D* and 3D *U-Net*. Execution order followed a physically motivated sequence: geometric transforms, then intensity transforms, then degradation. Full parameter specifications for both presets (*NO_AUG*, *LIGHT_AUG*) are provided in Supplementary Table S2.

### Data splitting and reproducibility

The dataset was partitioned into training (75%), validation (15%), and test (10%) sets at the stack level. Due to the limited number of subjects per dataset (1–5 individuals), the split was performed at the stack level; a subject-wise split was not feasible. The split was deterministic (seed = 42) and saved to a shared *split.json* file, ensuring all models were trained and evaluated on identical data partitions. Test sets contained 4 volumes per species–modality combination. All reported metrics were computed on complete 3D test volumes. Slice filtering applied only to the 2D slices of the slice-based models (Cellpose, Cellpose-SAM and micro-SAM): to their training slices and to the validation slices from which their validation loss was computed; for micro-SAM, these validation slices also determined early stopping and the selected checkpoint. The effective training-set size therefore differed slightly across models, but evaluation conditions were identical. For *nnU-Net* v2, the same split was enforced via a custom *splits_final.json* mapped to fold 0. Experiments were monitored using Comet ML^44^. For *StarDist3D* and 3D *U-Net*, training losses, validation metrics, and hyperparameters were logged directly via the *Comet API*. All final evaluation metrics were computed post hoc with the same evaluation code for all models. Code is available on GitHub at: https://github.com/podtyazhki1337/3d-neurons-segmentation. Trained model weights are available on Hugging Face at: https://huggingface.co/Podtyazhki1337/3d-neurons-segmentation. Data are available on Zenodo at https://doi.org/10.5281/zenodo.19812777.

### Cross-modality and cross-species evaluation

Cross-modality and cross-species transfer experiments were performed with *nnU-Net* v2 and *Cellpose-SAM*, the two most accurate methods in the within-domain evaluation (training of the *Cellpose-SAM* models for these experiments: Supplementary Table S12). No fine-tuning was applied on the target domain in any transfer experiment.

Cross-modality experiments assessed transfer between imaging modalities, with models trained on pooled data from all three species within one modality and tested on the other: all Oblique to DGC (n = 4 test volumes per species, 12 total) and all DGC to Oblique (n = 4 test volumes per species, 12 total). These are the same models as the “All DGC” and “All Oblique” pooled models. To test whether the different lateral pixel size (0.171 vs 0.115 µm) contributes to the transfer asymmetry, the test volumes were also resampled in XY for nnU-Net v2 to the pixel size of the training modality before prediction (by 0.6725 for DGC volumes and by 1.487 for oblique volumes), and the foreground probabilities were resampled back to the original grid before instance extraction. Cross-species experiments assessed transfer from rodent to human tissue: Rat + Mouse DGC to Human DGC (n = 4) and Rat + Mouse Oblique to Human Oblique (n = 4).

Additionally, mixed-species and mixed-modality pooling was evaluated under several training conditions: all three species within one modality (all DGC, all Oblique), all species across both modalities (all DGC and all Oblique), and human-only cross-modality pooling (Human DGC + Human Oblique). Each condition was tested on the relevant species–modality combinations (n = 4 test volumes each).

### Evaluation of metrics and statistical analysis

Segmentation performance was evaluated using both object-level and pixel-level metrics. Object-level performance was assessed using the Aggregated Jaccard Index (AJI)^45^, F1 score at IoU = 0.5^46^, object-wise IoU, precision, and recall, and mean Average Precision (mAP) across IoU thresholds (mAP at [0.5:0.95]). Pixel-level performance was evaluated using F1 score, IoU, precision, and recall. All metrics were computed on full 3D volumes. Performance is reported as mean ± standard deviation across test volumes, with variability computed at the volume level. All preprocessing, training, and evaluation pipelines were implemented in Python 3.11 with PyTorch 2.6.0 and TensorFlow 2.18.0/Keras 3.12.0 (CUDA 12.4). To assess statistical significance of performance differences between models, pairwise Wilcoxon signed-rank tests were applied to AJI values pooled across all six datasets (n = 24 paired observations per model pair: 6 datasets × 4 test volumes). Bonferroni correction was applied to account for multiple comparisons (36 pairwise tests across 9 model variants; corrected significance threshold α = 0.05/36 ≈ 1.39 × 10 ³) ^47^. Because test volumes are nested within species–modality domains, these comparisons provide descriptive evidence of performance differences rather than definitive subject-level inference.

To characterize segmentation errors beyond aggregate metrics, each ground truth and predicted instance of the within-domain experiments was assigned to a failure mode category. Ground truth and predicted instances were first matched one-to-one with the Hungarian algorithm on their 3D IoU, and pairs with IoU ≥ 0.5 were considered matched. The best-overlapping partner of an instance was the one with the highest IoU among those covering at least 10% of its volume. From the GT perspective, a matched soma was classified as split when two or more predictions had it as their best-overlapping soma, as boundary when it spanned at least five slices and at least 60% of its missed voxels lay in the first or last 20% of its z-extent, and as clean otherwise. An unmatched soma was classified as missed when no prediction covered at least 10% of its volume, as merged when its best-overlapping prediction was also the best-overlapping prediction of another soma, and as undersegmentation (detected, IoU < 0.5) otherwise. From the prediction perspective, matched predictions were counted as matched; their number therefore equals the number of clean, boundary and split somata. An unmatched prediction was classified as spurious when no soma covered at least 10% of its volume, as oversegmentation when its best-overlapping soma was also the best-overlapping soma of another prediction (a fragment of a soma covered by several predictions), and as undersegmentation otherwise (the only prediction assigned to its soma, IoU < 0.5). In a separate shared-component analysis, two annotated somata were considered touching when any of their voxels were 26-adjacent, and a ground-truth soma was counted as merged with a neighbour when the predicted component that overlapped it most also overlapped another ground-truth soma most (Supplementary Table S5). Depth-dependent segmentation quality was assessed using a within-object z-profile analysis. Each annotated neuron was divided into three zones based on relative z-position: start (z_rel ≤ 0.2), middle (0.2 < z_rel < 0.8), and end (z_rel ≥ 0.8). Per-slice Dice scores were computed between matched GT–prediction pairs and compared across zones using a one-sided Mann–Whitney U test (edge vs. middle). Additionally, a boundary-relaxed evaluation, in which predicted voxels within ±1 slice of the GT foreground along the z-axis were not counted as false positives, assessed the sensitivity of pixel-level metrics to a one-slice axial tolerance. Because slices within the same neuron are not independent, the reported p-values should be interpreted as approximate indicators of zonal effects. A one-sided test was chosen based on the physical expectation that optical contrast decreases toward axial boundaries.

### Computational requirements

Computational requirements were measured on the workstation used for training (one NVIDIA RTX A5000 GPU with 24 GB memory; Intel Xeon w3-2435 CPU), with one method running at a time (Table 2; Supplementary Tables S11a and S11b). Inference time was measured from the loaded image to the final instance labels, including intensity normalization and post-processing, for the four rat DGC test volumes (64 × 964 × 1292 voxels) and the four rat oblique test volumes (40 × 960 × 1280 voxels) after one warm-up run; the resulting instances were identical to the predictions evaluated in this study. The time per training iteration was measured with the batch size, patch size and numerical precision of each method, as the difference between a long and a short training run divided by the difference in iterations, so that start-up costs do not enter; multiplied by the number of training iterations of the released models, it gives the training time on a dedicated GPU without validation. Peak GPU memory is the maximum memory allocated by the deep-learning framework.

### Statistics and Reproducibility

The dataset comprises 240 stacks, 40 per species–modality combination, split at the stack level into 30 training, 6 validation and 4 test stacks per combination with a fixed seed; the split is published with the data. Each model configuration was trained once on the training stacks of its dataset. Reported values are means ± standard deviations over the 4 test stacks of each combination (n = 4), which are the replicates of the evaluation; no test stack was used for training, model selection or the choice of post-processing parameters. Methods were compared with two-sided Wilcoxon signed-rank tests on the Aggregated Jaccard Index of the 24 test stacks, paired by stack, with Bonferroni correction for 36 comparisons. Depth-dependent errors were tested separately for each dataset and model with one-sided Mann–Whitney U tests comparing the per-slice Dice of the boundary and middle zones of all annotated neurons in the test stacks. Tests were computed with SciPy; the scripts are available in the code repository.

## Data availability

All data supporting the findings of this study, including the XSoma3D dataset, are publicly available on Zenodo at https://doi.org/10.5281/zenodo.19812777^48^. Trained model weights are publicly accessible on Hugging Face at https://huggingface.co/Podtyazhki1337/3d-neurons-segmentation. The source data for Figures 4, 5 and 8 are provided in Supplementary Data 1.

## Code availability

The code used for data processing, analysis, and model development is available on GitHub at https://github.com/podtyazhki1337/3d-neurons-segmentation.^49^ It is also archived on Zenodo (https://doi.org/10.5281/zenodo.24320772). The analyses used Python 3.11, PyTorch 2.6.0, TensorFlow 2.18.0/Keras 3.12.0, nnU-Net v2 2.6.4, StarDist 0.9.1, Cellpose 3.0.11 and 4.0.5 and micro-SAM 1.7.5; the environment files of the repository list all package versions, and the repository contains scripts that reproduce the reported test results from the published data and models.

## Author contributions

**Viktor Pál:** Conceptualization, Methodology, Software, Validation, Formal analysis, Investigation, Data curation, Writing – original draft, Visualization, Writing – review & editing. **Miroslav Maiurov:** Conceptualization, Methodology, Software, Formal analysis, Investigation, Validation, Data curation, Writing – original draft, Visualization, Writing – review & editing. **Zoltán Péterfi:** Investigation, Data curation, Resources, Writing – review & editing. **Mariachiara Stellato:** Data curation, Writing – review & editing. **Pál Barzó:** Resources. **Gábor Molnár:** Resources, Supervision, Funding acquisition, Writing – review & editing. **Gábor Tamás:** Resources, Supervision, Funding acquisition, Writing – review & editing. **Filippo Piccinini:** Supervision, Writing – review & editing. **Péter Horváth:** Conceptualization, Supervision, Project administration, Funding acquisition, Resources, Writing – review & editing.

## Declaration of generative AI and AI-assisted technologies in the manuscript preparation process

During the preparation of this work the author(s) used ChatGPT (OpenAI) to increase readability and grammar check of the text. After using these tool services, the authors reviewed and edited the content as needed and took full responsibility for the content of the published article.

