## Supplementary material for "XSoma3D a large scale neuronal dataset revealing cross species generalization in label free microscopy"

### Supplementary materials

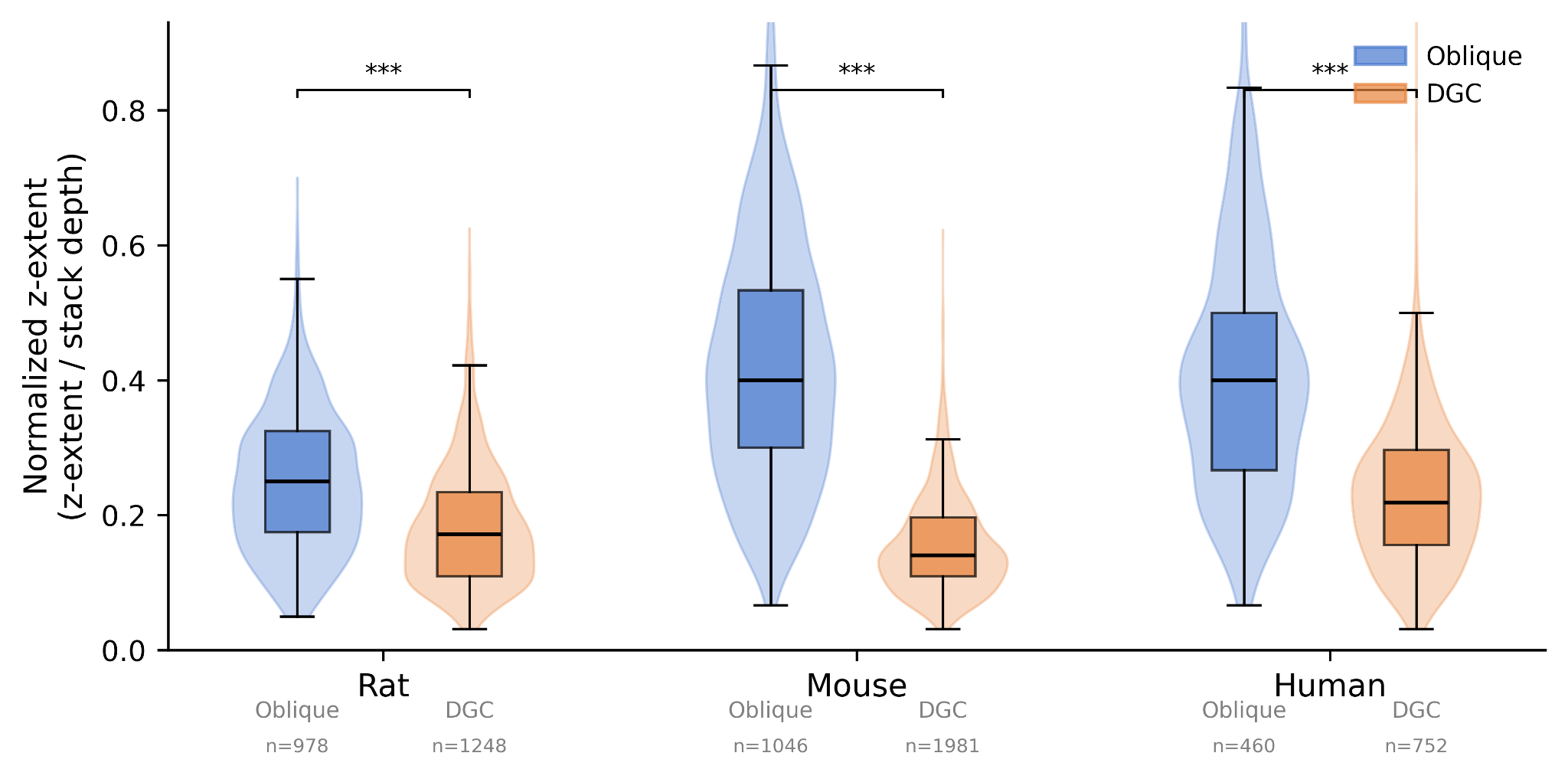

**Supplementary Figure 1.** **Normalized z-extent (z-extent / stack depth) of annotated neurons across species and imaging modalities.** Each data point represents one neuron. Oblique illumination yields larger normalized z-extents (0.24–0.44) than DGC (0.15–0.23) across all species, because the oblique stacks are shallower (30–40 vs. 61–64 slices); the absolute z-extents of the somata are similar in both modalities (mean 9.7–14.7 slices). All pairwise comparisons significant (Mann–Whitney U test, p < 10⁻¹⁹). Box: interquartile range; line: median; whiskers: 1.5 × IQR. n = number of annotated neurons.

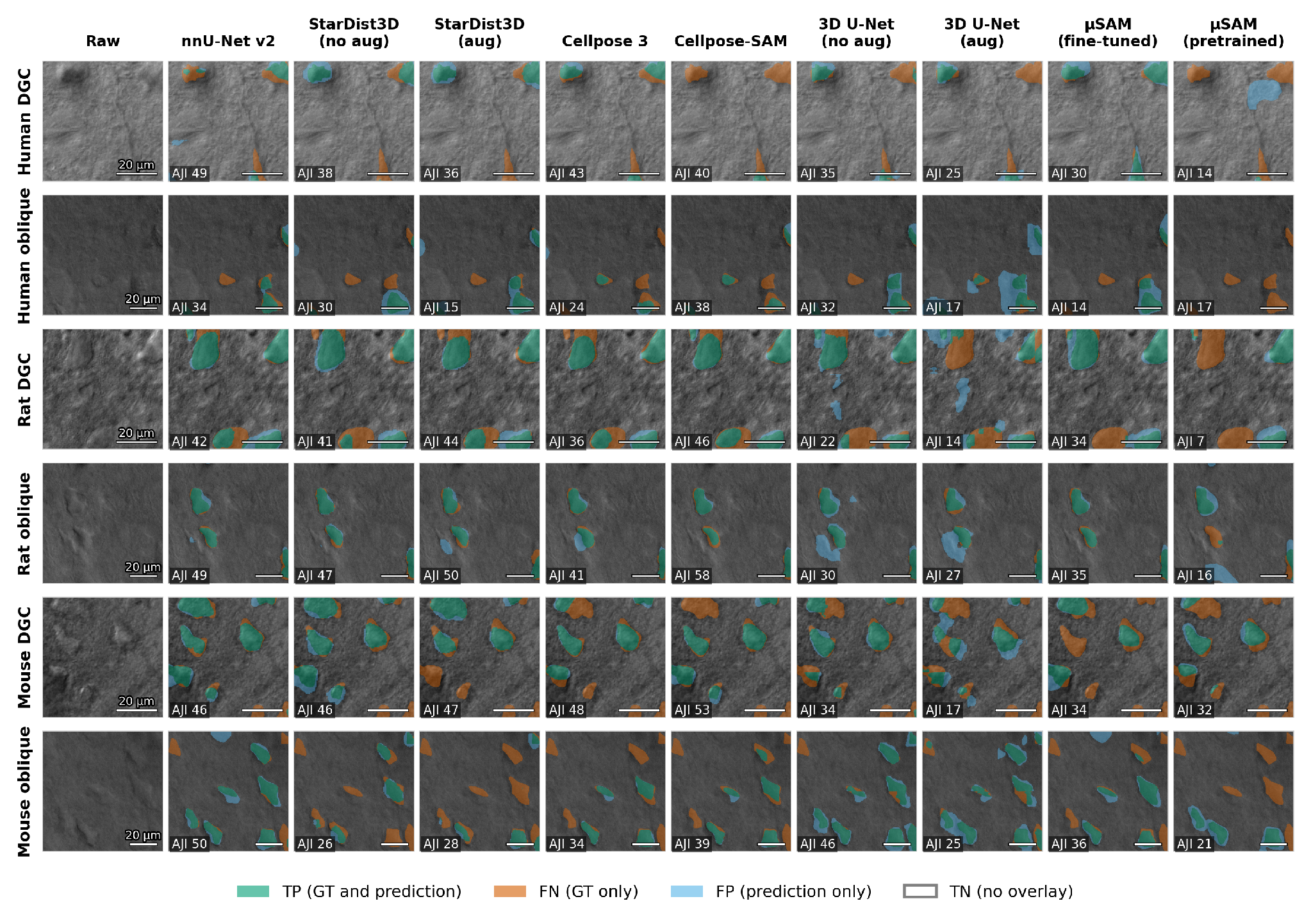

**Supplementary Figure 2.** Qualitative comparison of all benchmark methods. Ground truth and prediction are overlaid on one representative slice of each species–modality test set (rows): true-positive pixels (bluish green, ground truth and prediction), false-negative pixels (vermillion, ground truth only) and false-positive pixels (sky blue, prediction only); true-negative pixels are not coloured. The raw slice is shown without contrast adjustment. The number in each panel is the AJI (%) of the whole test volume. Selection without manual picking: the test volume whose nnU-Net v2 AJI is closest to the median of the four test volumes, in it the slice with the most annotated somata, and in that slice the 512 × 512-pixel window containing the most soma centres. Scale bars, 20 µm (labelled in the first panel of each row).

**Supplementary Table S1a.** Training and inference configurations for 3D U-Net, nnU-Net v2, StarDist3D, and Cellpose. CC = connected-component analysis. All models trained on NVIDIA RTX A5000 (24 GB VRAM, CUDA 12.4). Identical configurations applied across all six species–modality datasets. Post-processing of 3D U-Net and nnU-Net v2 was tuned per model on the validation data (Supplementary Table S9).

| **Parameter** | **3D U-Net** | **nnU-Net v2** | **StarDist3D** | **Cellpose** |
| --- | --- | --- | --- | --- |
| **Architecture** |  |  |  |  |
| Paradigm | Binary semantic seg. + CC | Self-configuring semantic seg. + CC | Star-convex polygon instance seg. | Gradient flow instance seg. |
| Encoder depth | 4 | Auto-configured | 2 | Built-in (cyto3) |
| Base filters | 16 | Auto-configured | n/a | n/a |
| Rays / channels | 1 (binary) | 1 (binary) | 128 rays | n/a |
| Dropout | SpatialDropout3D, 0.20 | n/a (framework default) | n/a | n/a |
| **Training** |  |  |  |  |
| Loss function | BCE + Dice | CE + Dice (framework) | StarDist loss (dist + prob) | Cellpose loss (built-in) |
| Patch size | (32, 256, 256) | Auto-configured | (12, 96, 96) | 2D slices |
| Batch size | 8 | Auto-configured | 20 | 8 (CLI default) |
| Epochs | 300 | 1000 | 400 | 500 |
| Learning rate | 3×10⁻⁴, decay ×0.5/500 steps | Framework default | 3×10⁻⁴, decay ×0.5/700 steps | 0.2 |
| Early stopping | Patience 40 (val Dice) | n/a (fixed 1000 ep.); checkpoint with the best validation pseudo-Dice | Best val Dice (every 5 ep.) | n/a |
| Training mode | 3D volumetric | 3D volumetric | 3D volumetric | 2D slice-by-slice (chunked CLI) |
| **Augmentation** |  |  |  |  |
| Protocol | NO_AUG / LIGHT_AUG | Built-in (rot, scale, elastic, gamma, mirror, noise, blur) | NO_AUG / LIGHT_AUG | Built-in |
| **Post-processing** |  |  |  |  |
| Instance method | CC (6-conn.) | CC (26-conn.) | NMS (built-in) Probability and NMS thresholds optimized on validation data | Gradient flow + stitching |
| Min. instance volume | Tuned on validation data with threshold and min. z-extent (Supplementary Table S9) | Tuned on validation data with threshold and min. z-extent (Supplementary Table S9) | n/a (NMS threshold) | n/a |
| 3D inference | Native 3D | Native 3D; official nnU-Net v2 predictor (sliding window, Gaussian weighting, mirroring TTA); unit voxel spacing (1 × 1 × 1), no resampling | Native 3D | do_3D=False, stitch=0.5 |
| **Preprocessing** |  |  |  |  |
| Intensity normalization | Per volume: 1st and 99.8th percentiles mapped to 0 and 1 (no clipping) | Framework default (per-volume z-score) | Per volume: 1st and 99.8th percentiles mapped to 0 and 1 (no clipping) | Built-in: per 2D slice, 1st and 99th percentiles mapped to 0 and 1 |
| **Software** |  |  |  |  |
| Framework / version | PyTorch 2.6.0, Keras 3 | nnU-Net v2 (editable install) | StarDist 0.9.x, TF/Keras | Cellpose 3.0.11 |
| Hardware | NVIDIA RTX A5000, 24 GB | NVIDIA RTX A5000, 24 GB | NVIDIA RTX A5000, 24 GB | NVIDIA RTX A5000, 24 GB |

**Supplementary Table S1b.** Micro-SAM configuration. ViT-B backbone with light microscopy pretrained weights. The SAM encoder and mask decoder were fine-tuned jointly with the UNETR-style instance segmentation decoder that AIS uses; the optional decoder-only training stage was not used. Intensities of each volume were scaled so that the 1st and 99.8th percentiles mapped to 0 and 255 (clipped to 8 bit). APG results are given in Supplementary Table S10.

| **Parameter** | **Value** |
| --- | --- |
| Backbone | ViT-B, light microscopy weights (vit_b_lm) |
| Segmentation mode | Automatic Instance Segmentation (AIS) APG evaluated in addition (Supplementary Table S10) |
| Fine-tuning: epochs | 100 (encoder, mask decoder and UNETR decoder, trained jointly) |
| Fine-tuning: learning rate | 1×10⁻⁵ |
| Fine-tuning: early stopping | Patience 15 (validation loss) |
| Objects per batch | 10 |
| Patch size | 768 × 768 (2D) |
| UNETR decoder | Trained jointly with the encoder; used by AIS (decoder-only stage not used) |
| Min. labels per slice | 2 |
| 3D assembly | Slice-by-slice + inter-slice linking |
| Gap closing | 2 slices |
| Min. z-extent | 2 slices |

**Supplementary Table S1c.** Cellpose-SAM configuration. Fine-tuning used the defaults of the Cellpose 4 training procedure, and 3D inference followed the protocol of the Cellpose 3 baseline (Supplementary Table S1a).

| **Parameter** | **Value** |
| --- | --- |
| Model | Cellpose-SAM (cellpose 4.0.5, pretrained model “cpsam”; SAM ViT-L image encoder, 305 M parameters) |
| Fine-tuning | Cellpose 4 training loop, all network parameters trained |
| Training data | 2D slices of the training stacks with ≥ 3 annotated instances (as for Cellpose 3); 663–1,618 slices per dataset |
| Validation | Slices of the validation stacks selected by the same rule (validation loss only); final model (epoch 100) used |
| Epochs | 100 |
| Optimizer | AdamW, weight decay 0.1 |
| Learning rate | 1×10⁻⁵; linear warm-up over 10 epochs, halved every 5 epochs over the last 50 epochs |
| Batch size / patch size | 1 / 256 × 256 (2D) |
| Precision | float32 weights, bfloat16 mixed precision (autocast) |
| Augmentation | Cellpose built-in: random rotation, horizontal flip, scaling 0.75–1.25 |
| Intensity normalization | 1st and 99th percentiles mapped to 0 and 1 (Cellpose default): per 2D slice in training, per volume at 3D inference (Cellpose 4 default for stitched 3D inference) |
| Object size | No diameter rescaling (native pixel size in training and inference) |
| 3D inference | 2D per slice (do_3D=False), stitch_threshold 0.5, min_size 15 voxels (as for Cellpose 3) |
| Training time | 6.3–12.8 h per dataset on one NVIDIA RTX A5000 (two trainings per GPU) |
| Software | cellpose 4.0.5, PyTorch 2.6.0 |

**Supplementary Table S2.** Augmentation pipeline configurations. Three presets were defined: NO_AUG (identity transform, ablation baseline), LIGHT_AUG (shared augmentation setting for the custom StarDist3D and 3D U-Net pipelines). Execution order: geometric → intensity → degradation. All intensity transforms are gated by per-sample probability (p) to prevent destabilization of models with intensity-sensitive loss functions. Em-dash (—) = transform disabled. Cellpose, Cellpose-SAM and nnU-Net v2 used their respective built-in augmentation pipelines; micro-SAM used framework defaults.

| **Transform** | **Probability** | **NO_AUG** | **LIGHT_AUG** |
| --- | --- | --- | --- |
| **Geometric transforms** |  |  |  |
| XY flips | 0.5 per axis | — | + |
| 90° XY rotation | 0.75 | — | + |
| **Intensity transforms** |  |  |  |
| Intensity scale | gated | — | [0.85, 1.15], p=0.5 |
| Intensity shift | gated | — | [−0.05, 0.05], p=0.5 |
| Gamma correction | gated | — | [0.9, 1.1], p=0.5 |
| Degradation |  |  |  |
| Gaussian noise | gated | — | σ=[0.005, 0.02], p=0.3 |

Implementation: Pure NumPy + SciPy, no framework dependency. Source: augmentations.py in the project repository.

**Supplementary Table S3.** Within-domain segmentation benchmark. All values reported as mean ± SD across test volumes (n = 4 per dataset). Object-level metrics computed at IoU threshold 0.5. mAP averaged over IoU thresholds 0.5–0.95 in steps of 0.05. Best metric per dataset shown in bold. 3D U-Net and nnU-Net v2 values use post-processing tuned on the validation data (Supplementary Table S9). Cellpose = Cellpose 3; Cellpose-SAM configuration in Supplementary Table S1c. (μSAM used a ViT-B backbone with light microscopy weights).

| **Dataset** | **Model** | **Training** | **AJI** | **F1@0.5** | **Prec@0.5** | **Rec@0.5** | **Pixel F1** | **Pixel IoU** | **Pixel Prec** | **Pixel Rec** | **mAP** |
| --- | --- | --- | --- | --- | --- | --- | --- | --- | --- | --- | --- |
|  |  |  | (%) | (%) | (%) | (%) | (%) | (%) | (%) | (%) | (0.5:0.95) |
| **Human DGC** |  |  |  |  |  |  |  |  |  |  |  |
|  | StarDist3D | no_aug | 36.34±5.41 | 30.92±6.68 | 36.23±6.12 | 27.13±6.72 | 55.69±2.82 | 38.64±2.76 | 58.04±2.35 | 53.86±5.40 | 5.17±0.99 |
|  | StarDist3D | aug | 35.66±5.14 | 30.10±9.25 | 38.33±7.64 | 25.25±9.87 | 54.66±2.75 | 37.66±2.65 | 56.24±1.97 | 53.73±6.76 | 6.09±2.66 |
|  | Cellpose | default | 41.06±7.55 | 26.18±10.88 | 18.50±8.72 | 45.88±13.84 | 62.94±6.45 | 46.25±6.86 | 73.23±2.93 | 55.81±9.17 | 13.49±5.48 |
|  | Cellpose-SAM | default | 40.56±3.32 | 24.50±3.73 | 18.15±2.51 | 38.32±8.67 | 60.96±3.39 | 43.92±3.43 | **78.58±4.87** | 50.32±5.68 | 12.25±2.47 |
|  | 3D U-Net | no_aug | 34.52±2.10 | 23.38±4.35 | 22.41±3.59 | 24.48±5.27 | 52.36±3.26 | 35.53±2.96 | 56.62±3.62 | 48.91±4.23 | 4.63±1.43 |
|  | 3D U-Net | aug | 18.48±4.38 | 3.63±3.97 | 3.46±3.79 | 3.82±4.17 | 35.02±6.40 | 21.41±4.71 | 35.65±3.30 | 35.04±9.46 | 0.57±0.57 |
|  | nnU-Net v2 | default | **47.91±8.08** | **58.38±8.76** | **52.32±6.99** | **67.80±16.15** | **67.59±4.98** | **51.26±5.87** | 68.13±4.79 | **67.66±8.13** | **22.87±7.37** |
|  | μSAM | pretrained | 15.58±3.85 | 2.72±1.91 | 1.68±1.24 | 7.52±4.51 | 31.71±3.95 | 18.91±2.84 | 28.58±6.04 | 37.49±5.69 | 1.76±1.63 |
|  | μSAM | fine-tuned | 22.80±4.33 | 12.34±9.52 | 12.61±8.80 | 12.37±10.24 | 42.93±4.48 | 27.44±3.67 | 48.76±11.30 | 40.98±7.59 | 2.33±1.65 |
| **Human Oblique** |  |  |  |  |  |  |  |  |  |  |  |
|  | StarDist3D | no_aug | 25.63±7.04 | 11.01±11.21 | 14.64±14.65 | 8.93±9.28 | 40.28±9.48 | 25.64±7.05 | 45.78±5.28 | 38.24±12.55 | 1.31±1.54 |
|  | StarDist3D | aug | 19.37±7.47 | 16.56±6.60 | 19.04±7.61 | 14.92±5.98 | 31.92±10.46 | 19.45±7.42 | 33.84±12.49 | 32.33±12.27 | 3.79±1.84 |
|  | Cellpose | default | 16.34±6.12 | 5.20±3.54 | 4.68±3.55 | 6.07±3.69 | 30.95±8.58 | 18.62±6.06 | 51.84±9.02 | 22.58±7.71 | 1.46±1.50 |
|  | Cellpose-SAM | default | 27.52±9.23 | 11.46±7.39 | 8.61±5.76 | **17.50±10.61** | 44.14±11.18 | 28.99±9.27 | 55.82±14.52 | 37.22±9.60 | 5.77±3.39 |
|  | 3D U-Net | no_aug | 24.79±7.27 | 12.44±8.80 | 12.02±9.02 | 13.13±8.55 | 42.49±10.68 | 27.55±8.47 | 35.79±8.55 | **52.35±14.12** | 3.19±2.17 |
|  | 3D U-Net | aug | 10.33±4.13 | 0.00±0.00 | 0.00±0.00 | 0.00±0.00 | 20.85±8.06 | 11.87±5.13 | 14.49±6.76 | 39.86±11.10 | 0.00±0.00 |
|  | nnU-Net v2 | default | **29.73±7.35** | **19.58±11.47** | **26.96±16.98** | 15.71±9.09 | **48.46±6.99** | **32.26±6.01** | **63.85±1.14** | 40.01±9.28 | **6.98±4.54** |
|  | μSAM | pretrained | 9.89±6.38 | 0.00±0.00 | 0.00±0.00 | 0.00±0.00 | 17.66±10.42 | 10.04±6.24 | 32.72±19.51 | 12.74±7.01 | 0.00±0.00 |
|  | μSAM | fine-tuned | 16.76±5.80 | 4.64±5.17 | 5.48±6.81 | 4.29±4.40 | 30.86±7.69 | 18.49±5.42 | 25.76±6.48 | 39.15±10.63 | 0.67±0.69 |
| **Rat DGC** |  |  |  |  |  |  |  |  |  |  |  |
|  | StarDist3D | no_aug | 38.68±1.92 | 43.93±3.86 | 45.26±6.75 | 42.99±2.27 | 56.73±3.06 | 39.67±3.00 | 60.32±6.18 | 53.96±3.33 | 10.57±0.99 |
|  | StarDist3D | aug | 40.16±2.22 | 55.26±7.75 | **54.97±9.62** | 55.71±6.12 | 58.34±1.69 | 41.21±1.70 | 61.87±1.83 | 55.37±3.60 | 14.43±1.75 |
|  | Cellpose | default | 30.94±6.12 | 12.31±4.95 | 8.71±3.65 | 21.18±7.39 | 53.67±2.27 | 36.71±2.12 | **76.04±1.51** | 41.61±3.19 | 5.72±2.81 |
|  | Cellpose-SAM | default | **47.31±2.18** | 40.25±3.31 | 31.48±3.31 | 56.20±4.27 | **65.86±1.82** | **49.13±2.03** | 75.96±4.16 | 58.21±1.15 | 19.78±2.32 |
|  | 3D U-Net | no_aug | 22.95±2.09 | 10.73±6.42 | 8.67±6.03 | 15.62±6.87 | 44.28±3.19 | 28.49±2.66 | 42.20±7.75 | 49.89±9.00 | 2.80±1.18 |
|  | 3D U-Net | aug | 14.77±2.88 | 1.76±1.77 | 1.66±1.73 | 1.98±2.00 | 29.96±2.60 | 17.65±1.78 | 38.10±8.87 | 26.90±6.14 | 0.32±0.34 |
|  | nnU-Net v2 | default | 42.44±1.39 | **56.36±4.88** | 50.81±4.93 | **63.42±5.40** | 62.83±2.72 | 45.86±2.91 | 53.85±3.06 | **75.77±5.15** | **22.82±0.86** |
|  | μSAM | pretrained | 8.13±6.65 | 1.94±2.11 | 1.26±1.44 | 4.55±3.90 | 17.64±12.16 | 10.17±7.51 | 14.51±12.86 | 31.61±13.87 | 1.09±1.14 |
|  | μSAM | fine-tuned | 31.27±2.10 | 17.19±5.30 | 13.75±4.79 | 23.65±5.69 | 50.19±3.84 | 33.59±3.42 | 45.01±3.89 | 57.44±6.74 | 6.56±1.73 |
| **Rat Oblique** |  |  |  |  |  |  |  |  |  |  |  |
|  | StarDist3D | no_aug | 40.62±5.13 | 38.35±10.03 | 37.69±9.65 | 39.26±10.60 | 58.87±4.84 | 41.88±4.75 | 56.43±4.46 | 61.87±7.08 | 9.46±4.74 |
|  | StarDist3D | aug | 40.60±7.97 | 39.81±15.13 | 39.28±14.71 | 40.80±16.12 | 58.34±7.17 | 41.55±7.20 | 56.20±6.41 | 61.51±11.07 | 9.90±5.32 |
|  | Cellpose | default | 36.08±6.75 | 28.76±10.60 | 22.64±9.22 | 39.93±11.68 | 59.19±2.77 | 42.09±2.81 | 68.49±5.81 | 52.43±3.50 | 9.41±4.86 |
|  | Cellpose-SAM | default | **50.01±5.78** | 51.06±9.46 | 43.39±7.21 | 63.07±16.40 | **68.73±3.15** | **52.44±3.69** | **70.68±3.19** | 67.14±5.15 | 20.27±7.45 |
|  | 3D U-Net | no_aug | 29.90±2.25 | 25.84±6.64 | 25.37±5.58 | 26.84±8.83 | 50.19±3.65 | 33.58±3.32 | 50.66±2.62 | 50.49±8.15 | 5.32±2.91 |
|  | 3D U-Net | aug | 21.72±2.97 | 8.01±5.88 | 7.07±4.81 | 9.35±7.47 | 40.53±4.60 | 25.52±3.64 | 42.57±4.82 | 38.82±4.84 | 1.68±1.67 |
|  | nnU-Net v2 | default | 49.80±2.44 | **69.82±2.42** | **63.07±3.34** | **78.72±6.05** | 68.12±2.57 | 51.71±2.91 | 62.30±3.68 | **75.27±1.65** | **22.92±3.20** |
|  | μSAM | pretrained | 23.37±4.64 | 11.32±3.01 | 8.21±2.48 | 18.80±4.50 | 40.72±7.26 | 25.81±5.49 | 29.96±7.09 | 67.77±7.74 | 4.13±0.98 |
|  | μSAM | fine-tuned | 41.22±4.20 | 40.11±4.43 | 35.00±4.03 | 47.02±5.15 | 64.12±3.69 | 47.29±3.91 | 58.51±6.34 | 71.50±2.26 | 14.33±1.49 |
| **Mouse DGC** |  |  |  |  |  |  |  |  |  |  |  |
|  | StarDist3D | no_aug | 46.14±2.95 | 56.44±7.72 | 60.43±5.24 | 53.26±10.22 | 65.26±1.77 | 48.45±1.93 | 69.04±3.11 | 62.04±3.14 | 15.17±4.59 |
|  | StarDist3D | aug | 45.80±3.84 | **60.93±9.51** | **66.56±6.31** | 56.81±12.53 | 65.09±2.69 | 48.30±2.92 | 69.97±3.08 | 61.30±5.65 | 16.14±5.04 |
|  | Cellpose | default | 41.30±4.28 | 32.48±4.87 | 26.31±4.47 | 43.10±6.53 | 61.50±3.70 | 44.51±3.94 | 78.38±1.65 | 50.83±5.27 | 12.60±3.02 |
|  | Cellpose-SAM | default | **51.09±4.34** | 49.81±6.01 | 43.70±3.92 | **58.12±9.64** | 69.29±3.52 | 53.12±4.15 | **85.75±2.56** | 58.31±4.81 | **21.63±6.27** |
|  | 3D U-Net | no_aug | 28.66±2.97 | 18.79±10.01 | 19.23±10.33 | 18.54±9.67 | 54.46±5.64 | 37.63±5.40 | 54.45±9.88 | 55.59±3.56 | 3.79±2.16 |
|  | 3D U-Net | aug | 13.61±2.52 | 0.95±1.65 | 0.81±1.40 | 1.16±2.01 | 36.00±5.95 | 22.11±4.36 | 36.98±6.10 | 35.29±6.59 | 0.25±0.43 |
|  | nnU-Net v2 | default | 46.58±3.95 | 56.70±4.43 | 60.14±0.98 | 54.41±8.75 | **72.28±2.27** | **56.64±2.78** | 74.85±2.10 | **70.00±3.86** | 21.58±5.71 |
|  | μSAM | pretrained | 24.36±5.92 | 9.55±0.33 | 6.93±0.36 | 15.46±1.23 | 42.81±8.01 | 27.56±6.43 | 44.87±12.36 | 42.08±4.07 | 3.56±0.55 |
|  | μSAM | fine-tuned | 32.31±3.82 | 28.51±4.63 | 30.44±4.44 | 27.20±5.84 | 59.57±3.88 | 42.53±3.95 | 66.42±4.13 | 54.12±4.46 | 8.09±2.22 |
| **Mouse Oblique** |  |  |  |  |  |  |  |  |  |  |  |
|  | StarDist3D | no_aug | 27.54±2.04 | 19.15±3.56 | 26.70±4.25 | 15.12±3.64 | 45.49±3.14 | 29.49±2.68 | 54.61±6.84 | 40.32±7.63 | 2.65±0.16 |
|  | StarDist3D | aug | 32.51±5.77 | 31.40±9.83 | 38.04±9.76 | 26.91±9.57 | 50.53±6.38 | 34.06±5.83 | 63.44±3.68 | 43.19±9.98 | 5.12±1.20 |
|  | Cellpose | default | 35.30±9.68 | 23.81±12.94 | 18.50±10.01 | 33.83±18.38 | 56.31±10.01 | 39.83±9.26 | 82.88±5.68 | 44.12±11.21 | 9.26±5.03 |
|  | Cellpose-SAM | default | 38.31±9.47 | 31.07±13.36 | 26.29±11.18 | 37.99±16.59 | 58.62±9.80 | 42.12±9.44 | **90.22±5.14** | 44.58±10.61 | 10.37±4.79 |
|  | 3D U-Net | no_aug | 43.88±3.32 | 52.80±7.11 | 54.72±5.78 | 52.21±10.37 | 63.86±2.65 | 46.96±2.82 | 62.16±9.04 | 69.41±12.20 | 14.18±2.21 |
|  | 3D U-Net | aug | 28.51±2.77 | 19.57±6.50 | 22.57±8.05 | 17.59±5.95 | 53.71±3.19 | 36.78±3.03 | 49.20±8.68 | 63.37±11.13 | 3.71±1.28 |
|  | nnU-Net v2 | default | **49.61±2.06** | **66.53±9.07** | **70.26±4.74** | **64.74±14.07** | **70.50±3.57** | **54.56±4.20** | 72.47±7.71 | **70.94±10.75** | **24.50±5.12** |
|  | μSAM | pretrained | 19.87±2.71 | 3.73±3.44 | 3.49±3.09 | 4.06±3.92 | 38.70±3.80 | 24.06±2.87 | 45.06±7.36 | 36.64±9.50 | 0.54±0.42 |
|  | μSAM | fine-tuned | 36.48±4.02 | 39.93±12.76 | 36.58±10.78 | 44.13±15.38 | 60.39±5.06 | 43.44±5.08 | 55.68±2.91 | 67.50±11.45 | 11.26±4.34 |

**Supplementary Table S4a.** GT-perspective failure modes (% of GT objects), aggregated across all six datasets. Category definitions (Methods of the main text): Clean = matched (Hungarian matching, IoU ≥ 0.5), with neither a split nor a boundary error; Boundary = matched and not split, but at least 60% of the missed voxels lie in the first or last 20% of the z-extent of the soma (somata spanning at least 5 slices); Underseg. = not matched, detected (IoU < 0.5); Missed = no prediction covers at least 10% of the soma; Merged = not matched, and the best-overlapping prediction of the soma is also that of another soma; Split = matched, and two or more predictions have this soma as their best-overlapping soma. nnU-Net v2 and 3D U-Net with the post-processing tuned on validation data.

| **Model** | **n** | **Clean** | **Boundary** | **Underseg.** | **Missed** | **Merged** | **Split** |
| --- | --- | --- | --- | --- | --- | --- | --- |
| nnU-Net v2 | 588 | 24.0 | 34.0 | 15.1 | 14.1 | 12.4 | 0.3 |
| StarDist3D (aug) | 588 | 16.5 | 24.7 | 25.0 | 31.0 | 2.7 | 0.2 |
| StarDist3D (no aug) | 588 | 14.3 | 21.3 | 30.1 | 32.0 | 2.0 | 0.3 |
| Cellpose | 588 | 9.2 | 18.2 | 44.9 | 20.9 | 0.0 | 6.8 |
| Cellpose-SAM | 588 | 16.8 | 27.6 | 39.1 | 11.6 | 0.7 | 4.3 |
| 3D U-Net (no aug) | 588 | 13.4 | 11.9 | 37.1 | 19.0 | 18.5 | 0.0 |
| 3D U-Net (aug) | 588 | 3.1 | 2.4 | 38.6 | 34.7 | 21.3 | 0.0 |
| μSAM (fine-tuned) | 588 | 7.1 | 20.2 | 33.8 | 25.7 | 11.9 | 1.2 |
| μSAM (pretrained) | 588 | 2.2 | 7.1 | 56.8 | 29.3 | 4.1 | 0.5 |

**Supplementary Table S4b.** Prediction-perspective failure modes (% of predicted objects), aggregated across all six datasets. Category definitions (Methods of the main text): Matched = matched to a soma (Hungarian matching, IoU ≥ 0.5; the number of matched predictions equals the number of Clean, Boundary and Split somata in Supplementary Table S4a); Overseg. = not matched, one of several predictions on the same soma (fragment); Underseg. = not matched, the only prediction on its soma, IoU < 0.5; Spurious = no soma covers at least 10% of the prediction. Note the large difference in total predictions (n) across models. nnU-Net v2 and 3D U-Net with the post-processing tuned on validation data (with the original post-processing, 3D U-Net produced 14,207 and 30,419 objects, 82–88% of them spurious).

| **Model** | **n** | **Matched** | **Overseg.** | **Underseg.** | **Spurious** |
| --- | --- | --- | --- | --- | --- |
| nnU-Net v2 | 598 | 57.4 | 1.3 | 20.1 | 21.2 |
| StarDist3D (aug) | 499 | 48.7 | 1.8 | 30.1 | 19.4 |
| StarDist3D (no aug) | 470 | 44.9 | 3.4 | 37.0 | 14.7 |
| Cellpose | 1,139 | 17.6 | 35.1 | 13.9 | 33.4 |
| Cellpose-SAM | 938 | 30.5 | 23.8 | 17.7 | 28.0 |
| 3D U-Net (no aug) | 666 | 22.4 | 1.8 | 40.7 | 35.1 |
| 3D U-Net (aug) | 789 | 4.1 | 9.4 | 35.9 | 50.7 |
| μSAM (fine-tuned) | 679 | 24.7 | 13.4 | 29.3 | 32.5 |
| μSAM (pretrained) | 1,548 | 3.7 | 14.7 | 18.4 | 63.2 |

**Supplementary Table S5.** Touching somata in the annotations and merges of nnU-Net v2. Two annotated somata are touching when any of their voxels are 26-adjacent (all 240 stacks). Merge rates refer to the test volumes and the within-domain nnU-Net v2 models: a ground-truth soma is counted as merged when the predicted component that overlaps it most also overlaps another ground-truth soma most. Merges were counted on the final nnU-Net v2 predictions (post-processing tuned on the validation data).

| Dataset | Stacks | Annotated somata | Somata touching a neighbour | Stacks with a touching pair | Test somata | Merged test somata | Merge rate, touching somata | Merge rate, other somata |
| --- | --- | --- | --- | --- | --- | --- | --- | --- |
| Human DGC | 40 | 753 | 53 (7.0%) | 19 | 58 | 6 | 80.0% | 3.8% |
| Human Oblique | 40 | 462 | 10 (2.2%) | 4 | 47 | 2 | 100.0% | 0.0% |
| Rat DGC | 40 | 1,249 | 176 (14.1%) | 32 | 94 | 14 | 33.3% | 10.5% |
| Rat Oblique | 40 | 988 | 75 (7.6%) | 21 | 79 | 2 | 0.0% | 2.6% |
| Mouse DGC | 40 | 1,981 | 480 (24.2%) | 38 | 194 | 46 | 68.0% | 8.3% |
| Mouse Oblique | 40 | 1,046 | 63 (6.0%) | 16 | 116 | 16 | 40.0% | 11.3% |
| All | 240 | 6,479 | 857 (13.2%) | 130 | 588 | 86 | 57.5% | 7.2% |

**Supplementary Table S6.** Cross-modality transfer with lateral resampling at inference (nnU-Net v2). AJI in %, mean ± SD over 4 test volumes. Native: test volumes at their acquisition pixel size. Resampled: test volumes resampled in XY to the pixel size of the training modality (DGC volumes by 0.6725, oblique volumes by 1.487) before prediction; foreground probabilities were resampled back to the original grid before instance extraction. Within-domain: model trained and tested on the same species–modality combination. All values with the final post-processing tuned on the validation data (Supplementary Table S9).

| Transfer | Test set | Within-domain | Transfer, native | Transfer, resampled |
| --- | --- | --- | --- | --- |
| Oblique → DGC | Human DGC | 47.91±8.08 | 27.20±3.80 | 33.18±5.18 |
| Oblique → DGC | Rat DGC | 42.44±1.39 | 19.32±4.31 | 19.36±4.78 |
| Oblique → DGC | Mouse DGC | 46.58±3.95 | 27.79±4.14 | 22.35±5.40 |
| DGC → Oblique | Human Oblique | 29.73±7.35 | 35.78±7.59 | 30.74±7.09 |
| DGC → Oblique | Rat Oblique | 49.80±2.44 | 35.69±3.48 | 35.28±3.68 |
| DGC → Oblique | Mouse Oblique | 49.61±2.06 | 33.02±4.94 | 40.88±5.43 |

**Supplementary Table S7.** Cross-modality and cross-species generalization (nnU-Net v2), all metrics. All models tested without fine-tuning on the target domain. Values reported as mean ± SD (n = 4 test volumes). Object-level metrics computed at IoU threshold 0.5. mAP averaged over IoU thresholds 0.5–0.95 in steps of 0.05. “All Oblique” / “All DGC” = trained on pooled data from all three species within that modality. “Rat+Mouse” = trained on rodent data only, tested on human. Post-processing was tuned on the validation data of the training domain (Supplementary Table S9).

| Test dataset | Training | AJI (%) | F1@0.5 (%) | Prec@0.5 (%) | Rec@0.5 (%) | Pixel F1 (%) | Pixel IoU (%) | Pixel Prec (%) | Pixel Rec (%) | mAP (0.5:0.95) |
| --- | --- | --- | --- | --- | --- | --- | --- | --- | --- | --- |
| Oblique → DGC |  |  |  |  |  |  |  |  |  |  |
| Human DGC | All Oblique | 27.20±3.80 | 23.27±12.07 | 23.09±12.10 | 23.47±12.05 | 43.80±5.17 | 28.18±4.33 | 77.28±4.00 | 30.85±5.13 | 6.63±4.18 |
| Rat DGC | All Oblique | 19.32±4.31 | 19.21±5.49 | 32.23±14.31 | 13.90±3.26 | 32.18±5.88 | 19.32±4.31 | 89.51±7.04 | 19.79±4.40 | 3.56±1.05 |
| Mouse DGC | All Oblique | 27.79±4.14 | 27.61±2.76 | 38.10±5.64 | 21.88±2.72 | 45.26±5.47 | 29.41±4.68 | 90.97±2.69 | 30.32±4.90 | 4.98±1.18 |
| DGC → Oblique |  |  |  |  |  |  |  |  |  |  |
| Human Oblique | All DGC | 35.78±7.59 | 29.66±12.95 | 31.70±16.95 | 28.85±11.02 | 55.72±5.78 | 38.84±5.65 | 54.59±10.62 | 58.28±5.97 | 8.79±4.99 |
| Rat Oblique | All DGC | 35.69±3.48 | 38.21±8.59 | 34.56±9.27 | 43.18±8.14 | 56.71±3.95 | 39.68±3.87 | 41.15±4.23 | 91.99±3.10 | 11.29±3.36 |
| Mouse Oblique | All DGC | 33.02±4.94 | 33.88±7.16 | 36.11±12.72 | 33.68±7.07 | 60.67±2.70 | 43.60±2.72 | 53.47±11.43 | 76.36±13.00 | 8.79±2.22 |
| Cross-species |  |  |  |  |  |  |  |  |  |  |
| Human DGC | Rat+Mouse DGC | 40.97±7.01 | 40.70±15.69 | 34.06±13.12 | 50.78±19.81 | 59.54±7.19 | 42.75±7.07 | 62.31±4.31 | 57.66±10.81 | 13.89±5.34 |
| Human Oblique | Rat+Mouse Oblique | 24.97±8.95 | 24.62±14.71 | 27.27±18.90 | 23.13±12.59 | 41.62±10.63 | 26.87±8.87 | 57.19±8.85 | 33.03±10.32 | 6.91±2.97 |

**Supplementary Table S8.** Mixed-modality and mixed-species training (nnU-Net v2), all metrics. “All DGC” / “All Oblique” = pooled across all three species within one modality. “All DGC+Obl.” = pooled across all species and both modalities. “Human DGC+Obl.” = human data pooled across both modalities. Values: mean ± SD (n = 4). Object-level metrics computed at IoU threshold 0.5. mAP averaged over IoU thresholds 0.5–0.95 in steps of 0.05. Post-processing was tuned on the validation data of the training domain (Supplementary Table S9).

| Test dataset | Training | AJI (%) | F1@0.5 (%) | Prec@0.5 (%) | Rec@0.5 (%) | Pixel F1 (%) | Pixel IoU (%) | Pixel Prec (%) | Pixel Rec (%) | mAP (0.5:0.95) |
| --- | --- | --- | --- | --- | --- | --- | --- | --- | --- | --- |
| Within-modality pooling: All DGC |  |  |  |  |  |  |  |  |  |  |
| Human DGC | All DGC | 50.96±8.91 | 62.54±15.86 | 54.27±11.75 | 74.62±22.86 | 70.28±5.95 | 54.49±6.90 | 70.27±4.50 | 70.88±9.69 | 26.73±10.97 |
| Rat DGC | All DGC | 47.66±4.20 | 58.40±2.14 | 54.63±3.03 | 62.93±3.23 | 67.19±4.62 | 50.76±5.06 | 69.35±4.55 | 65.57±7.07 | 25.00±2.06 |
| Mouse DGC | All DGC | 47.06±5.15 | 55.56±7.42 | 58.27±3.10 | 53.70±11.19 | 72.51±2.43 | 56.93±2.98 | 73.99±2.03 | 71.10±2.86 | 21.21±6.39 |
| Within-modality pooling: All Oblique |  |  |  |  |  |  |  |  |  |  |
| Human Oblique | All Oblique | 33.14±6.33 | 29.27±14.01 | 31.97±15.68 | 27.42±12.53 | 51.24±4.81 | 34.58±4.37 | 57.53±5.46 | 47.31±8.57 | 11.78±4.34 |
| Rat Oblique | All Oblique | 48.97±1.08 | 65.48±3.26 | 60.42±2.43 | 71.68±5.76 | 68.30±2.25 | 51.90±2.58 | 59.04±3.78 | 81.29±2.18 | 22.00±4.38 |
| Mouse Oblique | All Oblique | 51.27±4.26 | 69.30±8.84 | 70.36±3.48 | 69.24±14.00 | 70.65±4.62 | 54.81±5.42 | 75.20±6.68 | 68.41±10.35 | 25.25±6.82 |
| Cross-modality pooling: All DGC + Oblique |  |  |  |  |  |  |  |  |  |  |
| Human DGC | All DGC+Obl. | 49.61±8.26 | 63.99±15.30 | 55.74±12.84 | 75.78±20.39 | 69.12±7.08 | 53.25±8.04 | 65.99±5.02 | 73.07±11.05 | 25.37±7.84 |
| Rat DGC | All DGC+Obl. | 48.12±1.09 | 57.38±1.60 | 52.28±1.65 | 63.60±1.73 | 66.57±2.05 | 49.92±2.29 | 61.83±1.00 | 72.38±5.56 | 24.98±1.92 |
| Mouse DGC | All DGC+Obl. | 44.40±5.42 | 52.94±10.18 | 55.65±5.57 | 51.30±14.40 | 72.90±2.10 | 57.39±2.59 | 69.70±2.86 | 76.75±5.18 | 20.00±7.56 |
| Human Oblique | All DGC+Obl. | 36.87±5.54 | 35.33±9.50 | 45.66±15.91 | 31.98±12.01 | 54.49±4.82 | 37.60±4.55 | 61.42±10.14 | 50.30±7.82 | 13.76±3.14 |
| Rat Oblique | All DGC+Obl. | 48.70±2.48 | 64.41±4.73 | 62.04±5.54 | 67.36±6.25 | 67.97±3.75 | 51.61±4.21 | 60.13±6.23 | 78.82±2.99 | 20.82±4.69 |
| Mouse Oblique | All DGC+Obl. | 51.23±6.17 | 67.18±19.20 | 69.03±14.65 | 66.34±22.62 | 70.29±6.98 | 54.62±8.11 | 76.12±6.75 | 67.40±12.50 | 24.55±8.50 |
| Human cross-modality pooling |  |  |  |  |  |  |  |  |  |  |
| Human DGC | Human DGC+Obl. | 49.07±7.65 | 61.71±7.29 | 61.40±6.03 | 62.19±8.76 | 68.83±4.94 | 52.69±5.68 | 71.21±3.10 | 66.95±7.92 | 19.98±6.64 |
| Human Oblique | Human DGC+Obl. | 31.67±7.86 | 29.28±18.30 | 44.17±26.18 | 22.86±15.52 | 49.83±7.58 | 33.52±6.78 | 61.21±10.78 | 42.97±8.47 | 9.98±5.87 |

**Supplementary Table S9.** Post-processing of the semantic models tuned on validation data. Instances are connected components (26-connectivity for nnU-Net v2, 6-connectivity for 3D U-Net) of the thresholded foreground probability; components with a volume below the minimum volume (voxels) or a z-extent below the minimum z-extent (slices) are removed. Setting = threshold t, minimum volume and minimum z-extent with the highest mean AJI on the validation volumes of the training data, selected from t ∈ {0.3, 0.4, 0.5, 0.6, 0.7}, minimum volume ∈ {1 (3D U-Net only), 15, 100, 500, 1,000, 2,500, 5,000, 10,000, 20,000, 30,000, 40,000, 60,000} and minimum z-extent ∈ {1, 2, 3, 4, 6}. Transfer experiments use the setting of the source-domain model (Oblique → DGC: All Oblique; DGC → Oblique: All DGC). Original = setting of the original submission (nnU-Net v2: t = 0.5, minimum volume 15 voxels; 3D U-Net: t = 0.5, no size filter). Test-set values, mean ± SD (n = 4 test volumes).

| Test dataset | Model / training | Setting (t, min. volume, min. z-extent) | AJI original (%) | AJI tuned (%) | F1@0.5 original (%) | F1@0.5 tuned (%) | Pixel F1 original (%) | Pixel F1 tuned (%) | mAP original | mAP tuned |
| --- | --- | --- | --- | --- | --- | --- | --- | --- | --- | --- |
| Within-domain models |  |  |  |  |  |  |  |  |  |  |
| Human DGC | nnU-Net v2 | 0.7, 20,000, 1 | 47.83±7.20 | 47.91±8.08 | 44.74±5.73 | 58.38±8.76 | 67.47±4.52 | 67.59±4.98 | 22.03±7.06 | 22.87±7.37 |
| Human DGC | 3D U-Net no_aug | 0.5, 40,000, 1 | 31.73±1.57 | 34.52±2.10 | 1.71±0.39 | 23.38±4.35 | 49.98±2.84 | 52.36±3.26 | 5.12±1.16 | 4.63±1.43 |
| Human DGC | 3D U-Net aug | 0.7, 30,000, 1 | 18.68±4.15 | 18.48±4.38 | 0.03±0.03 | 3.63±3.97 | 35.21±5.14 | 35.02±6.40 | 0.57±0.57 | 0.57±0.57 |
| Human Oblique | nnU-Net v2 | 0.3, 20,000, 1 | 29.66±7.85 | 29.73±7.35 | 15.10±9.36 | 19.58±11.47 | 48.19±7.63 | 48.46±6.99 | 6.63±4.79 | 6.98±4.54 |
| Human Oblique | 3D U-Net no_aug | 0.5, 40,000, 1 | 21.88±5.91 | 24.79±7.27 | 0.73±0.55 | 12.44±8.80 | 38.59±8.83 | 42.49±10.68 | 3.19±2.17 | 3.19±2.17 |
| Human Oblique | 3D U-Net aug | 0.5, 30,000, 1 | 9.94±3.33 | 10.33±4.13 | 0.04±0.07 | 0.00±0.00 | 20.28±6.44 | 20.85±8.06 | 0.20±0.34 | 0.00±0.00 |
| Rat DGC | nnU-Net v2 | 0.7, 40,000, 1 | 38.19±1.63 | 42.44±1.39 | 36.29±5.05 | 56.36±4.88 | 59.49±2.67 | 62.83±2.72 | 20.97±2.23 | 22.82±0.86 |
| Rat DGC | 3D U-Net no_aug | 0.6, 2,500, 6 | 22.65±2.38 | 22.95±2.09 | 0.54±0.40 | 10.73±6.42 | 43.85±3.48 | 44.28±3.19 | 2.80±1.18 | 2.80±1.18 |
| Rat DGC | 3D U-Net aug | 0.7, 500, 6 | 14.98±2.72 | 14.77±2.88 | 0.15±0.16 | 1.76±1.77 | 30.13±2.37 | 29.96±2.60 | 0.32±0.34 | 0.32±0.34 |
| Rat Oblique | nnU-Net v2 | 0.7, 5,000, 1 | 48.66±2.44 | 49.80±2.44 | 59.80±5.98 | 69.82±2.42 | 67.04±2.51 | 68.12±2.57 | 23.51±3.56 | 22.92±3.20 |
| Rat Oblique | 3D U-Net no_aug | 0.5, 5,000, 1 | 29.81±2.43 | 29.90±2.25 | 9.49±2.53 | 25.84±6.64 | 50.17±3.46 | 50.19±3.65 | 5.32±2.91 | 5.32±2.91 |
| Rat Oblique | 3D U-Net aug | 0.7, 2,500, 1 | 21.56±2.90 | 21.72±2.97 | 1.82±1.27 | 8.01±5.88 | 40.32±4.49 | 40.53±4.60 | 1.68±1.67 | 1.68±1.67 |
| Mouse DGC | nnU-Net v2 | 0.7, 20,000, 1 | 44.94±4.39 | 46.58±3.95 | 45.20±4.16 | 56.70±4.43 | 72.35±1.92 | 72.28±2.27 | 20.94±5.60 | 21.58±5.71 |
| Mouse DGC | 3D U-Net no_aug | 0.7, 10,000, 1 | 27.23±3.19 | 28.66±2.97 | 1.68±1.04 | 18.79±10.01 | 54.27±5.70 | 54.46±5.64 | 3.66±2.14 | 3.79±2.16 |
| Mouse DGC | 3D U-Net aug | 0.7, 1, 4 | 13.58±2.52 | 13.61±2.52 | 0.21±0.36 | 0.95±1.65 | 36.12±5.97 | 36.00±5.95 | 0.25±0.43 | 0.25±0.43 |
| Mouse Oblique | nnU-Net v2 | 0.4, 20,000, 1 | 49.88±1.10 | 49.61±2.06 | 55.10±6.72 | 66.53±9.07 | 70.62±2.60 | 70.50±3.57 | 25.07±4.80 | 24.50±5.12 |
| Mouse Oblique | 3D U-Net no_aug | 0.4, 20,000, 1 | 43.47±3.27 | 43.88±3.32 | 19.36±4.12 | 52.80±7.11 | 63.37±2.07 | 63.86±2.65 | 14.85±1.73 | 14.18±2.21 |
| Mouse Oblique | 3D U-Net aug | 0.7, 20,000, 1 | 27.80±2.98 | 28.51±2.77 | 2.98±1.75 | 19.57±6.50 | 52.51±4.08 | 53.71±3.19 | 3.51±1.17 | 3.71±1.28 |
| Transfer and pooled models (nnU-Net v2) |  |  |  |  |  |  |  |  |  |  |
| Human DGC | All Oblique | 0.3, 10,000, 1 | 25.31±4.05 | 27.20±3.80 | 16.43±9.01 | 23.27±12.07 | 41.24±5.51 | 43.80±5.17 | 5.64±3.99 | 6.63±4.18 |
| Rat DGC | All Oblique | 0.3, 10,000, 1 | 17.29±3.86 | 19.32±4.31 | 13.28±2.46 | 19.21±5.49 | 29.38±5.55 | 32.18±5.88 | 2.50±1.24 | 3.56±1.05 |
| Mouse DGC | All Oblique | 0.3, 10,000, 1 | 26.07±4.45 | 27.79±4.14 | 20.94±3.01 | 27.61±2.76 | 42.37±5.21 | 45.26±5.47 | 3.34±1.17 | 4.98±1.18 |
| Human Oblique | All DGC | 0.5, 10,000, 4 | 35.75±7.43 | 35.78±7.59 | 26.77±11.18 | 29.66±12.95 | 55.69±5.66 | 55.72±5.78 | 8.79±4.99 | 8.79±4.99 |
| Rat Oblique | All DGC | 0.5, 10,000, 4 | 35.35±3.42 | 35.69±3.48 | 32.84±7.08 | 38.21±8.59 | 56.34±3.96 | 56.71±3.95 | 11.29±3.36 | 11.29±3.36 |
| Mouse Oblique | All DGC | 0.5, 10,000, 4 | 32.88±4.87 | 33.02±4.94 | 29.99±6.27 | 33.88±7.16 | 60.48±2.81 | 60.67±2.70 | 8.79±2.22 | 8.79±2.22 |
| Human DGC | Rat+Mouse DGC | 0.6, 20,000, 1 | 40.44±6.39 | 40.97±7.01 | 29.17±11.24 | 40.70±15.69 | 59.14±6.69 | 59.54±7.19 | 13.99±5.17 | 13.89±5.34 |
| Human Oblique | Rat+Mouse Oblique | 0.7, 10,000, 1 | 26.47±7.90 | 24.97±8.95 | 19.19±13.61 | 24.62±14.71 | 43.77±9.40 | 41.62±10.63 | 8.00±2.91 | 6.91±2.97 |
| Human DGC | All DGC | 0.5, 10,000, 4 | 50.80±8.82 | 50.96±8.91 | 51.66±11.15 | 62.54±15.86 | 70.15±5.91 | 70.28±5.95 | 26.73±10.97 | 26.73±10.97 |
| Rat DGC | All DGC | 0.5, 10,000, 4 | 48.91±4.02 | 47.66±4.20 | 47.12±6.13 | 58.40±2.14 | 67.20±4.33 | 67.19±4.62 | 25.20±2.02 | 25.00±2.06 |
| Mouse DGC | All DGC | 0.5, 10,000, 4 | 47.06±4.94 | 47.06±5.15 | 49.80±6.31 | 55.56±7.42 | 72.52±2.15 | 72.51±2.43 | 21.41±6.19 | 21.21±6.39 |
| Human Oblique | All Oblique | 0.3, 10,000, 1 | 31.95±8.07 | 33.14±6.33 | 22.24±11.24 | 29.27±14.01 | 50.67±5.55 | 51.24±4.81 | 10.77±4.42 | 11.78±4.34 |
| Rat Oblique | All Oblique | 0.3, 10,000, 1 | 49.79±1.03 | 48.97±1.08 | 63.00±2.52 | 65.48±3.26 | 69.03±1.85 | 68.30±2.25 | 22.48±4.00 | 22.00±4.38 |
| Mouse Oblique | All Oblique | 0.3, 10,000, 1 | 51.77±4.26 | 51.27±4.26 | 63.60±10.14 | 69.30±8.84 | 69.88±4.87 | 70.65±4.62 | 25.42±7.21 | 25.25±6.82 |
| Human DGC | All DGC+Obl. | 0.6, 20,000, 4 | 48.56±7.43 | 49.61±8.26 | 46.41±10.58 | 63.99±15.30 | 68.24±6.56 | 69.12±7.08 | 24.75±8.09 | 25.37±7.84 |
| Human Oblique | All DGC+Obl. | 0.6, 20,000, 4 | 38.03±6.16 | 36.87±5.54 | 28.40±13.60 | 35.33±9.50 | 56.26±4.62 | 54.49±4.82 | 14.28±3.48 | 13.76±3.14 |
| Rat DGC | All DGC+Obl. | 0.6, 20,000, 4 | 47.21±0.93 | 48.12±1.09 | 48.62±3.95 | 57.38±1.60 | 65.72±1.90 | 66.57±2.05 | 25.27±2.38 | 24.98±1.92 |
| Rat Oblique | All DGC+Obl. | 0.6, 20,000, 4 | 47.75±1.83 | 48.70±2.48 | 57.83±3.02 | 64.41±4.73 | 67.03±3.24 | 67.97±3.75 | 23.74±4.69 | 20.82±4.69 |
| Mouse DGC | All DGC+Obl. | 0.6, 20,000, 4 | 43.85±4.35 | 44.40±5.42 | 45.92±6.99 | 52.94±10.18 | 72.31±1.83 | 72.90±2.10 | 20.74±6.78 | 20.00±7.56 |
| Mouse Oblique | All DGC+Obl. | 0.6, 20,000, 4 | 51.43±4.26 | 51.23±6.17 | 59.59±10.73 | 67.18±19.20 | 70.92±4.73 | 70.29±6.98 | 26.39±8.37 | 24.55±8.50 |
| Human DGC | Human DGC+Obl. | 0.3, 30,000, 1 | 48.13±7.21 | 49.07±7.65 | 46.47±11.15 | 61.71±7.29 | 68.03±4.77 | 68.83±4.94 | 19.73±6.80 | 19.98±6.64 |
| Human Oblique | Human DGC+Obl. | 0.3, 30,000, 1 | 33.05±7.01 | 31.67±7.86 | 19.17±11.35 | 29.28±18.30 | 51.83±7.20 | 49.83±7.58 | 9.28±5.36 | 9.98±5.87 |

**Supplementary Table S10.** micro-SAM automatic instance segmentation (AIS, used in the main comparison) and automatic prompt generation (APG) with the same fine-tuned vit_b_lm checkpoints and the same 3D procedure (slice-wise segmentation, gap closing 2 slices, minimum z-extent 2 slices); micro-sam 1.7.5, default APG parameters. Values: mean ± SD (n = 4 test volumes). Over the 24 test volumes, APG − AIS was +0.24 points for AJI (Wilcoxon signed-rank test, p = 0.66), +2.03 for F1@0.5 (p = 0.08), +0.94 for mAP (p = 0.009) and −0.07 for pixel F1 (p = 0.88).

| Test dataset | Mode | AJI (%) | F1@0.5 (%) | Prec@0.5 (%) | Rec@0.5 (%) | Pixel F1 (%) | Pixel IoU (%) | Pixel Prec (%) | Pixel Rec (%) | mAP (0.5:0.95) |
| --- | --- | --- | --- | --- | --- | --- | --- | --- | --- | --- |
| Human DGC | AIS | 22.80±4.33 | 12.34±9.52 | 12.61±8.80 | 12.37±10.24 | 42.93±4.48 | 27.44±3.67 | 48.76±11.30 | 40.98±7.59 | 2.33±1.65 |
| Human DGC | APG | 24.40±5.93 | 13.70±9.63 | 13.74±9.66 | 13.84±9.61 | 42.22±5.01 | 26.89±4.02 | 45.33±13.60 | 42.57±7.93 | 3.66±2.23 |
| Human Oblique | AIS | 16.76±5.80 | 4.64±5.17 | 5.48±6.81 | 4.29±4.40 | 30.86±7.69 | 18.49±5.42 | 25.76±6.48 | 39.15±10.63 | 0.67±0.69 |
| Human Oblique | APG | 17.76±5.20 | 8.12±8.55 | 8.85±8.88 | 7.86±8.84 | 32.01±6.60 | 19.24±4.75 | 26.12±5.98 | 42.29±9.40 | 0.82±0.90 |
| Rat DGC | AIS | 31.27±2.10 | 17.19±5.30 | 13.75±4.79 | 23.65±5.69 | 50.19±3.84 | 33.59±3.42 | 45.01±3.89 | 57.44±6.74 | 6.56±1.73 |
| Rat DGC | APG | 29.15±4.10 | 17.26±4.29 | 14.19±4.25 | 22.67±3.11 | 49.41±5.51 | 32.99±4.82 | 42.41±6.74 | 60.82±6.88 | 7.45±0.89 |
| Rat Oblique | AIS | 41.22±4.20 | 40.11±4.43 | 35.00±4.03 | 47.02±5.15 | 64.12±3.69 | 47.29±3.91 | 58.51±6.34 | 71.50±2.26 | 14.33±1.49 |
| Rat Oblique | APG | 40.99±4.33 | 43.91±1.37 | 38.72±2.10 | 50.97±3.20 | 62.64±4.54 | 45.76±4.75 | 52.85±6.53 | 77.68±1.60 | 15.72±2.61 |
| Mouse DGC | AIS | 32.31±3.82 | 28.51±4.63 | 30.44±4.44 | 27.20±5.84 | 59.57±3.88 | 42.53±3.95 | 66.42±4.13 | 54.12±4.46 | 8.09±2.22 |
| Mouse DGC | APG | 33.47±5.29 | 31.48±5.99 | 33.88±7.45 | 29.75±5.92 | 60.63±3.67 | 43.60±3.80 | 63.56±5.88 | 58.22±3.46 | 8.96±2.85 |
| Mouse Oblique | AIS | 36.48±4.02 | 39.93±12.76 | 36.58±10.78 | 44.13±15.38 | 60.39±5.06 | 43.44±5.08 | 55.68±2.91 | 67.50±11.45 | 11.26±4.34 |
| Mouse Oblique | APG | 36.50±5.46 | 40.45±16.33 | 38.29±14.87 | 43.24±18.18 | 60.72±5.19 | 43.79±5.31 | 56.71±4.22 | 67.14±11.49 | 12.30±6.56 |

**Supplementary Table S11a.** Training cost of the segmentation methods (one NVIDIA RTX A5000 GPU with 24 GB; Intel Xeon w3-2435 CPU; one method at a time; rat DGC training data). Time per iteration = (duration of a long training run − duration of a short run) / difference in iterations, measured after a warm-up run, so that start-up, compilation and data preparation do not enter; it includes data sampling and augmentation where they run inside the training loop (nnU-Net v2: GPU step with one batch of its data loader reused, because its augmentation runs in 12 parallel processes; 3D U-Net: synthetic batches, data loading not included; StarDist3D: without augmentation). Estimated training time = time per iteration × training iterations of the released models (range over the models; validation not included). Recorded training time = wall-clock time of the original trainings (training logs, Comet, checkpoints), during which the GPUs were partly shared with other trainings and validation was included. Iterations: nnU-Net v2, 1000 epochs × 250 (the human DGC model used batch size 6); 3D U-Net, 75 per epoch until early stopping (72–216 epochs); StarDist3D, 400 epochs × 300; micro-SAM, until early stopping; Cellpose 3, 500 epochs over chunks of 400 slices; Cellpose-SAM, 100 epochs over all training slices. Pretrained micro-SAM was not trained; the augmented 3D U-Net and StarDist3D models have the same networks. GB = 1024³ bytes.

| Method | Parameters (M) | Batch × patch, precision | Time per iteration (s) | Time per image (s) | Peak GPU memory (GB) | Training iterations per model | Estimated training time (h) | Recorded training time (h) |
| --- | --- | --- | --- | --- | --- | --- | --- | --- |
| nnU-Net v2 | 44.7 | 2 × 32 × 256 × 256 (human DGC: 6 ×), mixed precision | 0.199 (batch 6: 0.569) | 0.099 | 4.4 (batch 6: 12.3) | 250,000 | 13.8–39.5 | 14.7–43.5 |
| 3D U-Net | 5.7 | 8 × 32 × 256 × 256, float32 | 0.881 | 0.110 | 18.7 | 5,400–16,200 | 1.3–4.0 | 1.5–5.3 |
| StarDist3D | 1.2 | 20 × 12 × 96 × 96 (rescaled), float32 | 0.097 | 0.005 | 2.1 | 120,000 | 3.2 | 12.0–21.4 |
| micro-SAM | 103.3 | 1 × 768 × 768 (2D), mixed precision | 0.634 | 0.634 | 16.1 | 32,140–93,860 | 5.7–16.5 | 6.8–19.5 |
| Cellpose 3 | 6.6 | 8 × 224 × 224 (2D), float32 | 0.148 | 0.018 | 2.1 | 17,762–24,375 | 0.7–1.0 | not recorded |
| Cellpose-SAM | 304.6 | 1 × 256 × 256 (2D), bfloat16 autocast | 0.194 | 0.194 | 8.4 | 66,300–161,800 | 3.6–8.7 | 6.3–12.8 |

**Supplementary Table S11b.** Inference cost of the segmentation methods (same hardware). Time per test volume from the loaded image to the final instance labels (intensity normalization, network, post-processing), mean ± SD over the four rat DGC (64 × 964 × 1292 voxels) and the four rat oblique (40 × 960 × 1280 voxels) test volumes after one warm-up run; the instances were identical to the predictions evaluated in the manuscript. First run = the warm-up run (includes cuDNN autotuning and compilation). Peak GPU memory: maximum allocated by the framework (PyTorch or TensorFlow) and maximum used memory of the GPU reported by nvidia-smi (includes the CUDA context and memory cached by the framework; TensorFlow keeps the memory it has once allocated). nnU-Net v2 with mirroring test-time augmentation; micro-SAM in AIS mode.

| Method | DGC volume (s) | Oblique volume (s) | First run, DGC / oblique (s) | Model loading, DGC / oblique (s) | Peak GPU memory, framework (GB) | Peak GPU memory, nvidia-smi (GB) |
| --- | --- | --- | --- | --- | --- | --- |
| nnU-Net v2 | 63.8 ± 0.2 | 38.4 ± 0.0 | 64 / 38 | 6 / 3 | 5.7 | 6.2 |
| 3D U-Net | 4.0 ± 0.1 | 2.9 ± 0.0 | 11 / 4 | 1 / 1 | 3.9 | 8.3 |
| StarDist3D | 3.2 ± 0.8 | 3.2 ± 1.2 | 10 / 4 | 1 / 0 | 2.6 | 8.5 |
| micro-SAM | 22.9 ± 0.2 | 14.2 ± 0.1 | 24 / 14 | 2 / 1 | 3.0 | 4.1 |
| Cellpose 3 | 19.8 ± 1.5 | 12.7 ± 0.3 | 22 / 13 | 0 / 0 | 0.5 | 1.0 |
| Cellpose-SAM | 73.2 ± 1.8 | 45.3 ± 0.4 | 74 / 45 | 2 / 2 | 1.5 | 3.4 |

**Supplementary Table S12.** Cross-modality, cross-species and pooled training with Cellpose-SAM. The experiments and the training, validation and test splits are those of nnU-Net v2 (Tables 3 and 4 of the main text). Each model was fine-tuned from the Cellpose-SAM weights with the protocol of the within-domain Cellpose-SAM models (Supplementary Table S1c) for a fixed budget of 161,800 iterations (100 epochs of 1,618 slices drawn at random from the pooled training slices; 1,618 is the number of training slices of the largest within-domain training set, mouse DGC) and applied to the test volumes with the 3D inference of the within-domain models. Values in %, mean ± SD over the 4 test volumes (n = 4). Object-level F1 at IoU threshold 0.5; mAP averaged over IoU thresholds 0.5–0.95 in steps of 0.05. AJI relative to within-domain = AJI divided by the AJI of the within-domain model of the same method on the test dataset (from the rounded values). nnU-Net v2 values as in Tables 3 and 4.

| Test dataset | Training | AJI (%) | F1@0.5 (%) | Pixel F1 (%) | mAP (0.5:0.95) | AJI relative to within-domain (%) | nnU-Net v2 AJI (%) | nnU-Net v2 AJI relative to within-domain (%) |
| --- | --- | --- | --- | --- | --- | --- | --- | --- |
| Oblique → DGC |  |  |  |  |  |  |  |  |
| Human DGC | All Oblique | 15.11±4.20 | 0.00±0.00 | 29.63±5.64 | 0.00±0.00 | 37 | 27.20±3.80 | 57 |
| Rat DGC | All Oblique | 11.34±3.48 | 0.00±0.00 | 23.33±7.16 | 0.00±0.00 | 24 | 19.32±4.31 | 46 |
| Mouse DGC | All Oblique | 16.28±3.06 | 4.16±1.49 | 30.06±5.13 | 0.77±0.26 | 32 | 27.79±4.14 | 60 |
| DGC → Oblique |  |  |  |  |  |  |  |  |
| Human Oblique | All DGC | 25.98±4.37 | 11.02±7.49 | 44.03±4.95 | 3.34±2.45 | 94 | 35.78±7.59 | 120 |
| Rat Oblique | All DGC | 37.21±4.28 | 37.26±4.82 | 58.23±3.72 | 15.02±3.97 | 74 | 35.69±3.48 | 72 |
| Mouse Oblique | All DGC | 34.20±6.76 | 29.78±11.00 | 54.76±9.27 | 6.31±2.50 | 89 | 33.02±4.94 | 67 |
| Cross-species |  |  |  |  |  |  |  |  |
| Human DGC | Rat+Mouse DGC | 28.89±4.56 | 9.11±4.19 | 49.39±6.92 | 3.34±2.42 | 71 | 40.97±7.01 | 86 |
| Human Oblique | Rat+Mouse Oblique | 12.23±5.16 | 2.70±4.68 | 22.60±8.05 | 0.77±1.33 | 44 | 24.97±8.95 | 84 |
| Within-modality pooling: All DGC |  |  |  |  |  |  |  |  |
| Human DGC | All DGC | 36.09±7.09 | 19.26±6.01 | 57.42±6.18 | 8.76±3.60 | 89 | 50.96±8.91 | 106 |
| Rat DGC | All DGC | 43.67±1.92 | 36.67±6.00 | 62.37±0.84 | 15.50±1.54 | 92 | 47.66±4.20 | 112 |
| Mouse DGC | All DGC | 48.49±3.00 | 46.78±3.92 | 66.93±3.08 | 18.91±4.75 | 95 | 47.06±5.15 | 101 |
| Within-modality pooling: All Oblique |  |  |  |  |  |  |  |  |
| Human Oblique | All Oblique | 24.57±5.81 | 9.15±6.65 | 42.52±5.74 | 2.87±1.87 | 89 | 33.14±6.33 | 111 |
| Rat Oblique | All Oblique | 49.96±5.01 | 49.51±9.04 | 68.54±2.34 | 22.45±3.61 | 100 | 48.97±1.08 | 98 |
| Mouse Oblique | All Oblique | 41.85±10.09 | 34.74±11.80 | 60.96±8.79 | 12.18±4.71 | 109 | 51.27±4.26 | 103 |
| Cross-modality pooling: All DGC + Oblique |  |  |  |  |  |  |  |  |
| Human DGC | All DGC+Obl. | 31.11±2.44 | 17.69±9.62 | 50.69±4.02 | 5.67±2.90 | 77 | 49.61±8.26 | 104 |
| Rat DGC | All DGC+Obl. | 30.63±6.30 | 17.51±9.25 | 50.29±5.58 | 4.63±2.83 | 65 | 48.12±1.09 | 113 |
| Mouse DGC | All DGC+Obl. | 44.54±2.28 | 42.36±3.62 | 63.37±2.66 | 14.80±3.66 | 87 | 44.40±5.42 | 95 |
| Human Oblique | All DGC+Obl. | 21.43±5.07 | 6.72±4.04 | 37.28±6.01 | 2.13±1.80 | 78 | 36.87±5.54 | 124 |
| Rat Oblique | All DGC+Obl. | 45.81±5.49 | 45.74±6.75 | 66.67±2.27 | 18.71±3.52 | 92 | 48.70±2.48 | 98 |
| Mouse Oblique | All DGC+Obl. | 39.35±11.29 | 31.63±14.35 | 57.93±10.70 | 10.64±5.82 | 103 | 51.23±6.17 | 103 |
| Human cross-modality pooling |  |  |  |  |  |  |  |  |
| Human DGC | Human DGC+Obl. | 37.31±3.94 | 19.09±3.89 | 58.16±5.40 | 10.47±4.10 | 92 | 49.07±7.65 | 102 |
| Human Oblique | Human DGC+Obl. | 28.78±6.92 | 8.17±5.06 | 48.60±5.13 | 4.95±3.10 | 105 | 31.67±7.86 | 107 |

**Supplementary Data 1.** Source data of the graphs in Figures 4, 5 and 8 (Excel workbook). Fig4_AJI: Aggregated Jaccard Index (%) of every method on each test volume (bars of Figure 4: mean, error bars: SD of these values). Fig5_z_profile: mean per-slice Dice in each relative z-bin, averaged over the neuron slices of each dataset and then over the three species of a modality. Fig8a_GT and Fig8b_pred: share (%) of ground-truth and predicted objects in each failure-mode category over the 24 test volumes, with the number of objects (n).
